# Combinatorial host and viral glycoform landscapes tune SARS-CoV-2 receptor recognition

**DOI:** 10.64898/2026.12.09.772520

**Authors:** Constanza E. Espada, Joseph Zaia, Joseph T. Nigro, Qiongying Yang, Thomas J. DeLiberto, Yizhi J. Tao, Jeffrey C. Chandler, Xiu-Feng Wan

**Author notes:** Correspondence: Dr. Xiu-Feng Wan, or Dr. Jeffrey Chandler.

## Abstract

SARS-CoV-2 entry is mediated by binding of the spike receptor-binding domain (RBD) to angiotensin-converting enzyme 2 (ACE2), with interaction strength commonly used to assess receptor compatibility and infer host susceptibility. Although glycans on ACE2 and spike can modulate this interaction, how glycoform heterogeneity influences receptor recognition across host species and viral variants remains unclear. Here, we integrated biolayer interferometry with site-specific glycoproteomics to determine how host and viral glycoform landscapes shape ACE2–RBD interactions across species, variants, and biosynthetic contexts. We show that receptor-binding phenotypes depend on the paired glycoform landscapes of both binding partners. Whereas human ACE2 interactions remain comparatively stable across biosynthetic contexts, cervid ACE2 displays pronounced variant-dependent sensitivity to glycoform remodeling. Glycoform differences at the interface-proximal ACE2 sites N53 and N90 were associated with altered binding phenotypes. Together, these findings reveal host and viral glycoform landscapes jointly influence SARS-CoV-2 receptor binding and highlight biosynthetic context as an important consideration when interpreting receptor compatibility across species.

**Author Summary:** Viruses must interact with molecules on host cells to initiate infection, and differences in these interactions can influence which animal species a virus can infect. For SARS-CoV-2, the spike protein interacts with the host receptor ACE2. Both proteins carry complex carbohydrate structures, known as glycans, that can influence how they interact. Here, we examined how variation in these glycans affects binding between SARS-CoV-2 and ACE2 from humans and deer. We found that receptor binding depends on the glycosylation patterns of both viral and host proteins, with particularly pronounced effects in deer ACE2. We also found that the cellular systems used to produce these proteins can influence their glycosylation and measured binding properties. These findings highlight an additional source of variation in virus–receptor interactions and the importance of considering glycosylation when studying potential viral host range.

## Introduction

Cell entry is a critical determinant of viral cross-species transmission and is governed by interactions between viral surface proteins and host receptors. For SARS-CoV-2, entry is initiated through binding of the viral spike receptor-binding domain (RBD) to the host receptor angiotensin-converting enzyme 2 (ACE2) [1], with the strength and compatibility of this interaction influencing viral host range and transmission potential. Since its emergence in 2019, SARS-CoV-2 has repeatedly spilled over into non-human hosts. Transmission of SARS-CoV-2 to domestic animals [2–4] and wildlife [5–9] has been well documented, raising concerns regarding the establishment of sustained animal transmission cycles. Accordingly, comparative ACE2–RBD binding studies have become widely used to evaluate host susceptibility, zoonotic potential, and viral adaptation across species [10, 11].

Protein glycosylation participates in several fundamental biological processes, including cell adhesion [12], receptor activation [13] and signal transduction [14]. Likewise, glycosylation of viral surface proteins contributes to multiple aspects of viral pathogenesis by regulating protein folding and stability [15], modulating immune recognition [16, 17], and influencing viral tropism [18, 19]. Both the host ACE2 receptor and the SARS-CoV-2 spike are extensively glycosylated. Human ACE2 contains six *N*-glycosylation sites within its peptidase domain (N53, N90, N103, N322, N432, and N546), as well as multiple *O*-glycosylation sites [20]. Among these, glycans at N53, N90, and N322 have been implicated in modulating interactions between ACE2 and the SARS-CoV-2 RBD [21–24]. The SARS-CoV-2 spike protein, in turn, contains 22 *N*-glycosylation sites, including 13 within the S1 domain, with glycans estimated to shield approximately 40–60% of the protein surface [25, 26]. Although glycans on both ACE2 and spike have been shown to modulate RBD-ACE2 binding affinity, prior studies have largely focused on human systems and have primarily treated glycosylation as a site-specific [21, 24] or binary feature [23, 27] rather than as a heterogeneous glycoform landscape. Recent glycan remodeling studies further suggest that distinct spike glycoforms can differentially regulate ACE2 binding affinity and receptor engagement across structural contexts [28].

In practice, receptor-binding studies commonly rely on recombinant proteins produced in heterologous expression systems, including mammalian and insect cells, each of which can generate distinct glycosylation profiles [22, 23, 29, 30]. Emerging evidence further suggests that modulation of spike glycosylation can alter ACE2 interaction dynamics and protein trafficking, highlighting the functional sensitivity of spike–ACE2 interactions to biosynthetic context [30]. However, the extent to which expression-system–dependent glycoform heterogeneity influences measured binding affinity remains poorly understood. This limitation may be particularly important in comparative host-range studies, where relatively modest differences in receptor engagement are frequently interpreted biologically despite being measured using proteins produced in different biosynthetic contexts [4, 23, 29]. Because glycosylation is highly sensitive to cellular processing pathways, recombinant protein production itself may alter measured receptor-binding profiles. As a result, the utilization of different protein production platforms may contribute to inconsistencies across studies and complicate interpretation of receptor-binding measurements. This is especially problematic in wildlife systems, where ACE2 sequence and native glycosylation may differ substantially from both human ACE2 and the glycosylation patterns produced by cell lines used for recombinant protein production.

Free-ranging white-tailed deer (WTD) are now recognized as an important SARS-CoV-2 reservoir [5, 6, 9, 31]. We previously showed that cervid ACE2 exhibits variant-dependent differences in RBD binding, with reduced affinity for Wuhan-Hu-1 and Delta compared with Alpha, Beta, Gamma, and Omicron [32]. Cervid ACE2 orthologs also differ from human ACE2 in the distribution of *N*-linked glycosylation sites, raising the possibility that species-specific glycoform heterogeneity may further shape receptor engagement. Here, we integrated biophysical binding measurements with site-specific glycoproteomics to define how glycosylation of ACE2 and RBD modulates ACE2-RBD interactions across host species, viral variants, and recombinant expression systems. By integrating glycoproteomic and functional analyses, we tested the hypothesis that ACE2–RBD binding reflects not only protein sequence but also the combinatorial glycoform landscapes of both binding partners. This framework enabled us to evaluate how biosynthetic context influences interpretation of receptor-binding measurements used to assess viral host range and cross-species transmission potential.

## Results

### Biosynthetic context reshapes ACE2–RBD interaction phenotypes across host species

To assess how biosynthetic context influences ACE2-RBD interactions, we expressed human, WTD, and elk ACE2, along with RBDs from the Wuhan-Hu-1, Alpha, and Delta variants (Table S1), in Chinese hamster ovary (CHO) or 293F cell lines. Proteins produced in these host systems are known to exhibit profound differences in glycosylation landscapes, such as α-2,6-sialylation and α-1,3/4-fucosylation, enabling comparative analysis of how biosynthetic context influences measured receptor–binding profiles [29, 33]. Binding affinities between ACE2 and RBD proteins were quantified by bio-layer interferometry (BLI).

Human ACE2 (hACE2) contains six *N*-glycosylation sites within its peptidase domain (N53, N90, N103, N322, N432 and N546) (Fig. 1a). Sequence alignment showed that cervids retain most hACE2 *N*-sequons but lose N103 and N322 through N103S and N322H substitutions, while gaining a new sequon at N299. A broader comparison of ACE2 orthologs further uncovered substantial species-specific variation in *N*-glycosylation site architecture (Fig. S1). Rat ACE2 contains an additional sequon at N82 and retains N299, whereas skunk ACE2 possesses unique sequons at N216 and N607. Both orthologs carry the N103S substitution, while only rat ACE2 contains N322Q. Notably, the substitutions D216N in rat and D299N in skunk ACE2 do not generate functional sequons owing to the absence of the Asn^(N)^-X-Ser^(S)^/Thr^(T)^ consensus motif. Similarly, although skunk ACE2 contains N546, the corresponding sequon is disrupted by a T548R substitution. Mapping these sites onto the ACE2–RBD complex revealed that N53, N90, and N322 are positioned proximal to the binding interface [20, 34] (Fig. 1b). The SARS-CoV-2 spike protein possesses 22 *N*-glycosylation sites, 13 of which are located within the S1 subunit; among these, two sites (N331 and N343) reside within the RBD. These RBD glycosylation sites are conserved across the Wuhan-Hu-1, Alpha, and Delta SARS-CoV-2 variants analyzed here (Fig. 1c).

**Figure 1.**
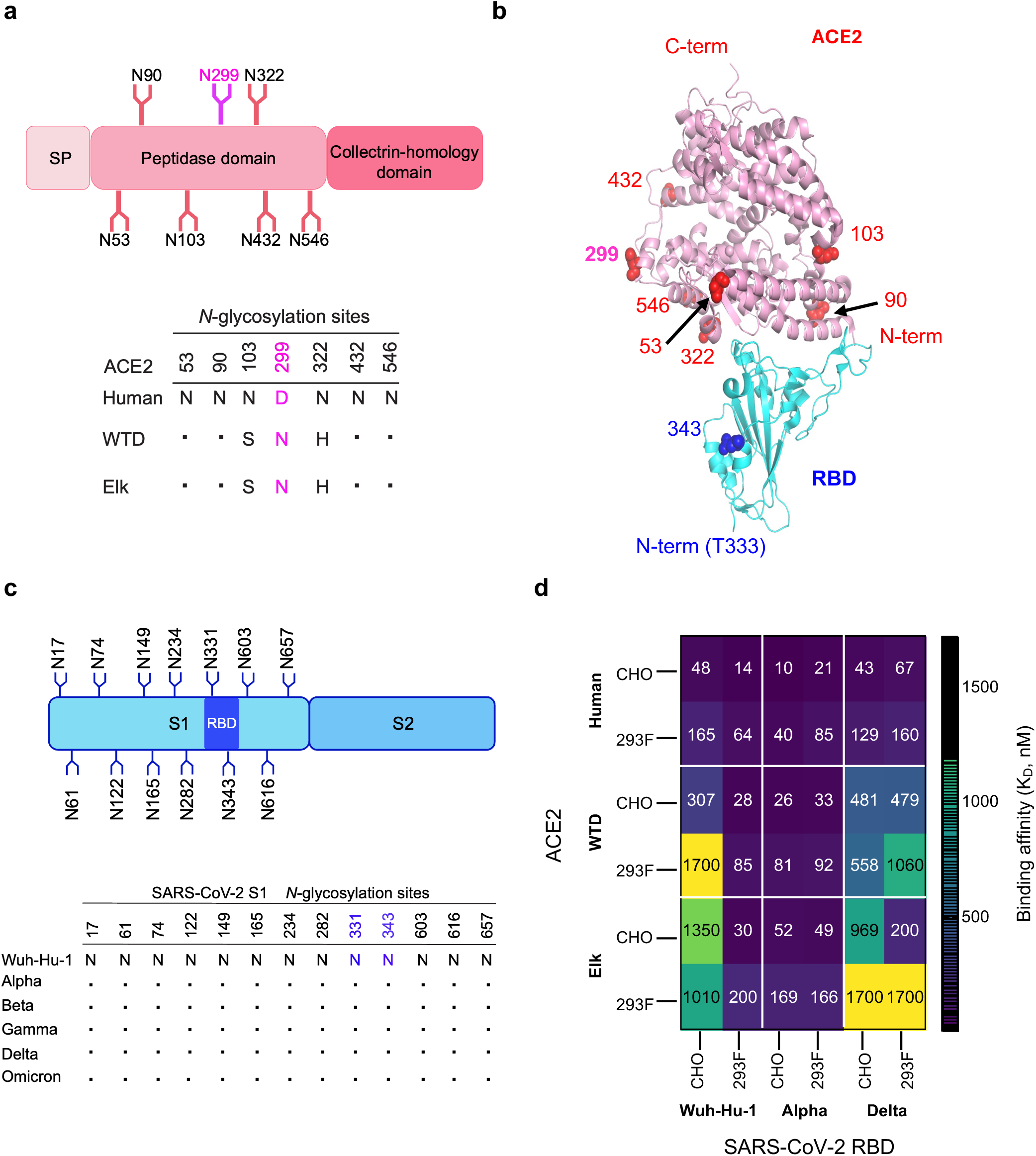
Biosynthetic context differentially shapes ACE2–RBD interaction phenotypes across host species. **a)** Schematic of ACE2 glycosylation sites and *N*-linked glycan sequons across human and cervid ACE2 orthologs. Cervid N299 sequon is highlighted in magenta. Human ACE2 was used as the reference sequence for residue numbering. SP: signal peptide. **b**) Structure of human ACE2-Wuh-Hu-1 RBD (PDB ID: 6M0J [34]) highlighting ACE2 and RBD *N*-glycosylation sites proximal to the binding interface. Cervid N299 is highlighted in magenta. **c**) Schematic of SARS-CoV-2 S1 spike glycosylation sites across Wuhan-Hu-1, Alpha, and Delta variants. Wuhan-Hu-1 spike was used as the reference sequence for residue numbering. *N*-sequons within the receptor binding domain (RBD) are highlighted in blue. **d**) Heatmap showing binding affinities between human or cervid ACE2 proteins and SARS-CoV-2 RBDs produced in 293F or CHO cells, measured by bio-layer interferometry (BLI). Human ACE2 was included as a reference control. Representative sensograms are shown in Fig. S1, and kinetic parameters are summarized in Table S2.

Given the proximity of several ACE2 and RBD glycosylation sites to the binding interface, we next examined the impact of glycosylation on receptor engagement. Whereas RBD binding to hACE2 remained comparatively stable across variants and expression systems, cervid ACE2 exhibited variant- and expression system-dependent differences in binding affinity. These effects were most evident for the Wuhan-Hu-1 and Delta RBDs, while binding to the Alpha RBD was comparatively unaffected (Fig. 1d, Fig. S1b and Table S2). For Wuhan-Hu-1 RBD, binding to cervid ACE2 increased when the RBD was expressed in 293F cells, whereas CHO-expressed RBD reduced affinity when paired with 293F-expressed cervid ACE2. In contrast, for the Delta variant, 293F-expressed RBD combined with 293F-expressed cervid ACE2 reduced binding affinity, while pairing 293F-expressed RBD with CHO-expressed ACE2 resulted in higher binding affinity.

These findings support a model in which ACE2–RBD interaction properties are influenced by the combined glycosylation states of both viral and host proteins. Rather than reflecting intrinsic properties of ACE2 or RBD alone, the observed binding differences were associated with the specific pairing of their glycoform landscapes.

### Expression system–dependent remodeling of ACE2 glycoform landscapes

We characterized the site-specific glycosylation profiles of human and cervid ACE2 expressed in 293F and CHO cells by LC–MS/MS. Glycosylation-site occupancy was broadly similar across species and expression systems (typically 50–100%; Fig. 2a). In contrast, the number of detected glycopeptides and the distribution of glycoforms varied between expression systems, with several sites exhibiting greater glycoform diversity in 293F-derived proteins (Figs. 2a,b and Tables S3 and S4). These differences indicate that biosynthetic context primarily influences glycoform composition rather than glycosylation-site occupancy.

**Figure 2.**
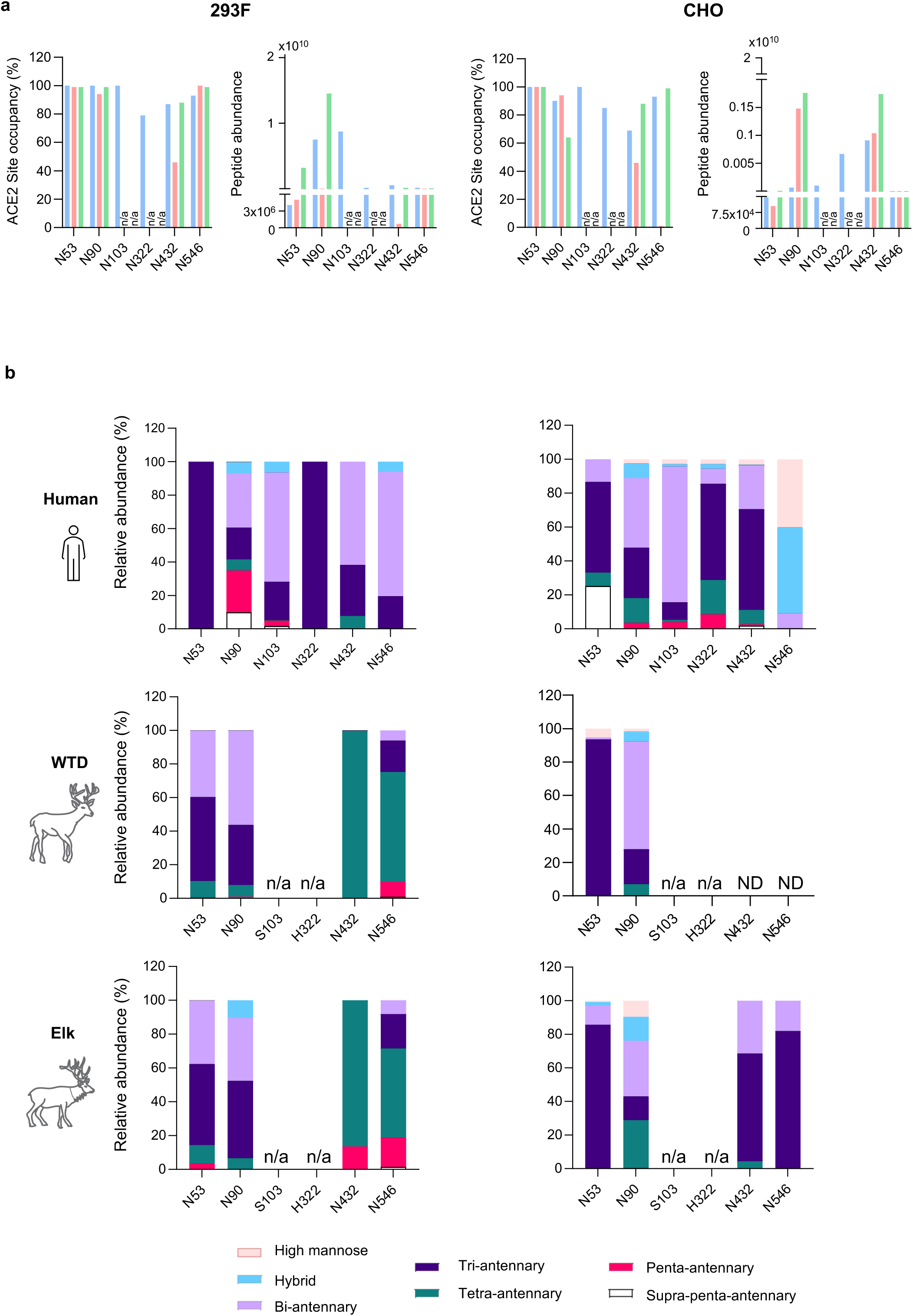
ACE2 *N*-glycosylation across distinct biosynthetic contexts is dominated by complex glycans. **a**) Site occupancy (*left*) and peptide abundance (*right*) were calculated for each glycosylation site based on the ratio of deamidated sequon peptide abundance to total peptide abundance: (deamidated peptide)/(total peptide). The number of peptides detected is reported in Table S3. **b**) Relative abundance of glycan classes across ACE2 glycosylation sites from human, white-tailed deer (WTD), and elk ACE2 proteins expressed in 293F or CHO cells. Glycoforms were grouped according to structural class, including high-mannose, hybrid, bi-antennary, tri-antennary, tetra-antennary, penta-antennary, and supra-antennary glycans. Relative abundances were calculated from the combined intensity of all glycoforms detected at each glycosylation site by LC–MS/MS. Abundance values are presented in Table S4. n/a: not applicable. ND: not detected.

To define expression system-dependent differences, we first examined the four *N*-glycosylation sites shared between human and cervid ACE2. Overall, ACE2 proteins from both 293F and CHO cells were predominantly modified with complex glycans ranging from bi- to penta-antennary structures. The main exception was hACE2 N546, where CHO-expressed protein contained a substantial proportion (∼50%) of high-mannose and hybrid glycans (Fig. 2b and Table S4).

The most pronounced remodeling occurred at the interface-proximal glycosylation sites N53 and N90. At N53, only four glycopeptides were detected in 293F-derived hACE2, substantially fewer than in the corresponding WTD and elk proteins (Table S3). CHO-derived hACE2 carried mainly tri-antennary glycans with minimal fucosylation (Figs. 2b, 3 and S2). In contrast, cervid ACE2 expressed in 293F cells exhibited comparable abundances of bi- and tri-antennary glycans, with more than 60% of glycoforms carrying terminal sialic acid residues. CHO-derived cervid ACE2 displayed simpler glycoform profiles dominated by tri-antennary glycans with no detectable terminal modifications (Figs. 2, 3, and S2).

**Figure 3.**
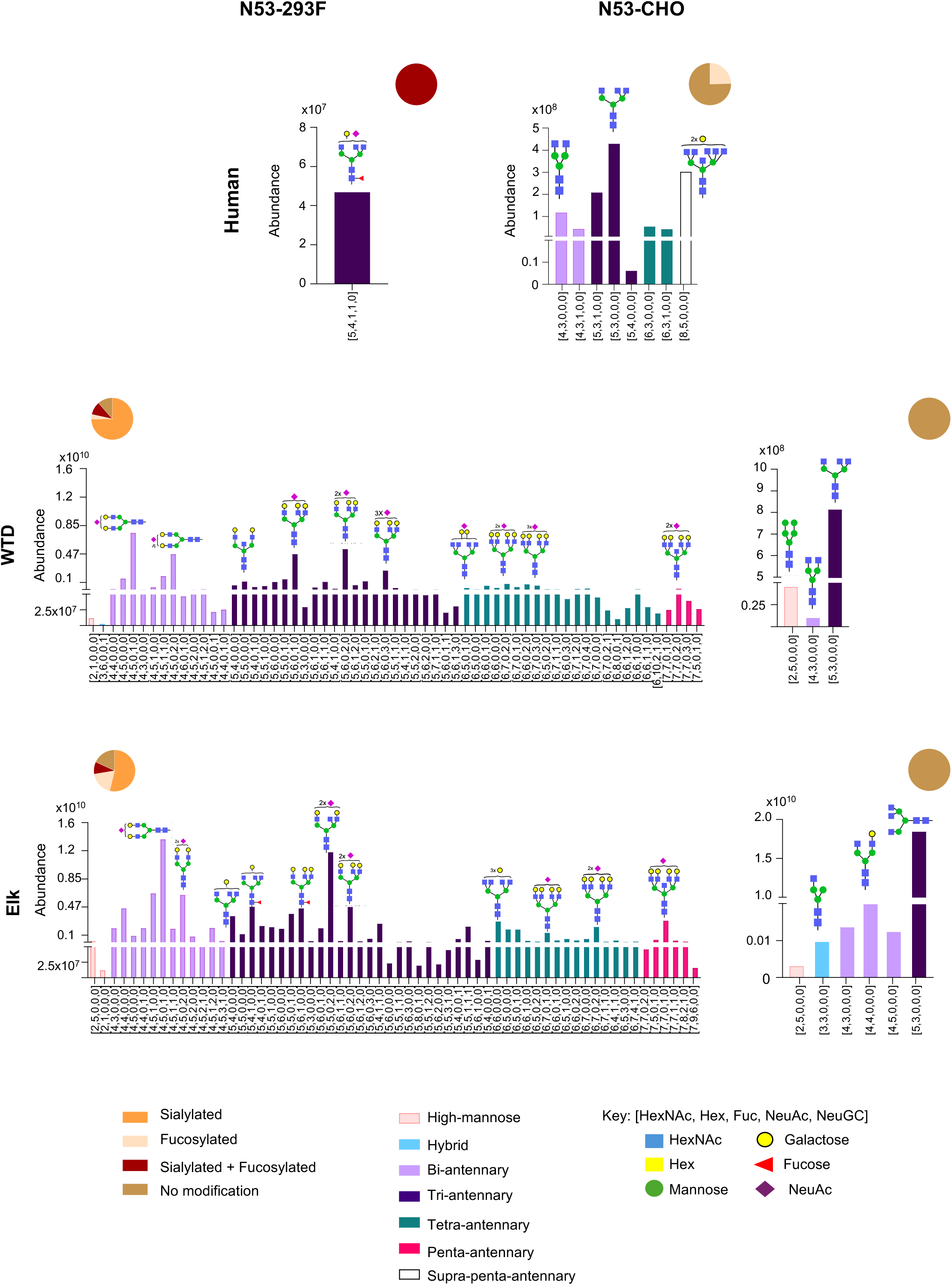
Expression system–dependent remodeling of ACE2 N53 glycoforms. Site-specific glycoform distributions at ACE2 residue N53 were determined by LC-MS/MS for human, white-tailed deer (WTD) and elk ACE2 proteins expressed in 293F or CHO cells. Glycans were grouped according to structural features and composition. The pie chart shows relative abundance of terminal glycan modifications. Glycan compositions are represented as [HexNAc; Hex; Fuc; NeuAc; NeuGC]. *Y-*axis represents relative glycoform abundance.

Expression system-dependent remodeling was similarly evident at N90. Whereas 293F-expressed hACE2 carried a broad spectrum of glycoforms, spanning hybrid to supra-penta-antennary structures, cervid ACE2 was enriched in bi- and tri-antennary glycans carrying both terminal fucose and sialic acid. In CHO-derived proteins, hACE2 retained both fucosylated and dual-modified glycans, whereas cervid ACE2 was predominantly modified by fucosylated glycans with little or no detectable sialylation (Figs. 2, 4, and S2).

**Figure 4.**
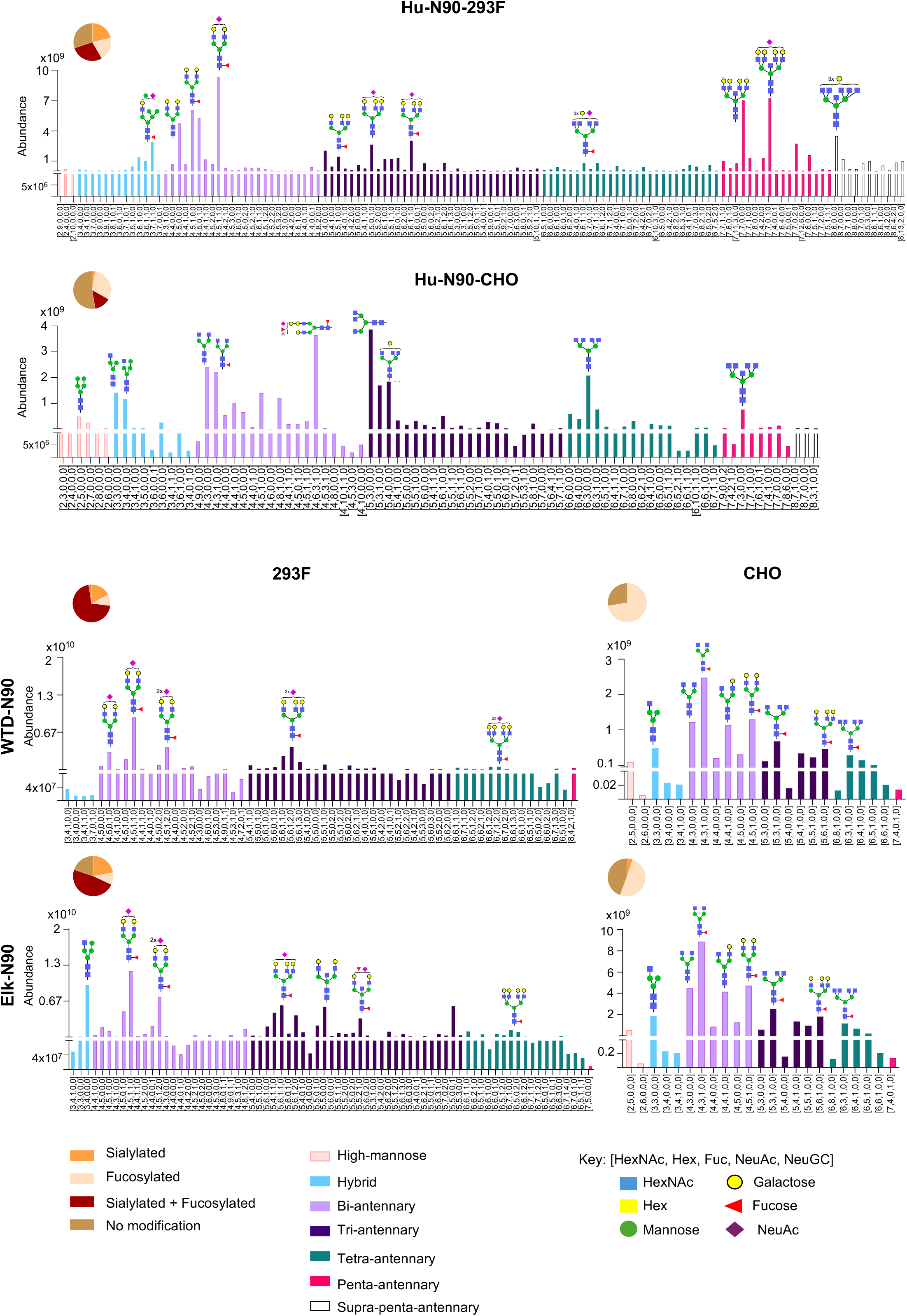
Cervid ACE2 N90 glycoform landscapes are strongly influenced by biosynthetic context. Site-specific glycoform distributions at ACE2 residue N90 were determined by LC-MS/MS for human, white-tailed deer (WTD) and elk ACE2 proteins expressed in 293F and CHO cells. Glycans were grouped according to structural features and composition. The pie chart shows relative abundance of terminal glycan modifications. Glycan compositions are represented as [HexNAc; Hex; Fuc; NeuAc; NeuGC]. *Y-*axis represents relative glycoform abundance.

In contrast, glycosylation differences at N432 and N546 were comparatively modest. At N432, hACE2 displayed similar antenna distributions in both expression systems, although dual sialylated-fucosylated glycans were more abundant in 293F-derived protein (Figs. 2, S2 and S3). In contrast, 293F-derived cervid ACE2 was enriched in dual-modified tetra-antennary glycans, whereas CHO-derived elk ACE2 was predominantly modified by fucosylated tri- and tetra-antennary glycans (Figs. 2, S2 and S3). Glycosylation at N432 was below the limit of detection in CHO-expressed WTD ACE2 (Fig. S3). At N546, 293F-derived hACE2 was predominantly occupied by bi-antennary glycans, whereas cervid ACE2 carried comparable abundances of tri-, tetra-, and penta-antennary glycans, more than 70% of which contained both terminal sialic acid and fucose (Figs. 2, S2 and S4). In CHO-derived hACE2, approximately half of the glycans at N546 were high-mannose or hybrid structures, whereas the corresponding site in elk ACE2 was predominantly occupied by fucosylated tri-antennary glycans. Glycosylation at N546 was below the limit of detection in CHO-derived WTD ACE2 (Fig. S4).

Among proteins expressed in 293F cells, human and cervid ACE2 exhibited distinct patterns of *N*-glycan sialylation. More than 80% of sialylated *N*-glycans on human ACE2 were monosialylated, whereas more than 40% of sialylated *N*-glycans on cervid ACE2 contained bi-, tri-, or tetrasialylated structures, which may alter the local electrostatic environment at the RBD–ACE2 interface.

Together, these findings demonstrate that biosynthetic context remodels ACE2 glycoform landscapes despite broadly similar site occupancy. The most pronounced remodeling occurred at the interface-proximal sites N53 and N90, where increased glycoform complexity and terminal modifications in 293F-derived cervid ACE2 may contribute to the expression system-dependent binding phenotypes observed in Fig. 1.

### Comparative glycoproteomics reveals species-specific ACE2 glycosylation profiles

We next examined glycosylation at species-specific ACE2 sequons to determine how gains and losses of *N*-glycosylation sites contribute to interspecies glycoform diversity. Glycans at N103 and N322 were detected exclusively in hACE2, reflecting the absence of these sequons in cervid ACE2. Both sites were predominantly occupied by bi- and tri-antennary glycans in 293F and CHO-derived hACE2 proteins (Fig. 2b). However, terminal glycan processing differed markedly between the two expression systems. At N103, glycans were highly sialylated in 293F-expressed hACE2 but predominantly fucosylated in CHO-derived protein (Figs. S2 and S5). In contrast, N322 carried predominantly fucosylated glycans in both expression systems.

The cervid-specific N299 glycosylation site exhibited greater sialylation in WTD and elk ACE2 expressed in 293F cells. In contrast, glycosylation at WTD N299 was below the limit of detection in CHO-expressed protein, whereas CHO-derived elk ACE2 carried predominantly fucosylated glycans at this site (Fig. S6).

Rat and skunk ACE2 further illustrate the diversity of mammalian ACE2 glycosylation landscapes (Figs. S7 and S8). Sialylated glycans were detected at low abundance only in rat ACE2, with skunk ACE2 lacking detectable sialylation (Fig. S2). Rat N53 displayed a broad distribution of bi- and tri-antennary glycans, whereas skunk N53 was predominantly occupied by bi-antennary structures. Rat ACE2 contains an additional N-glycosylation sequon at N82 that is absent in humans and the other species examined (Fig. S1). Because rat N82 and N90 reside on the same glycopeptide, glycosylation at these sites was analyzed together. The N82/N90 glycopeptide exhibited the greatest glycan diversity in rat ACE2, spanning high-mannose to supra-penta-antennary structures. In contrast, skunk N90 was enriched in bi- and tri-antennary glycans (Fig. S8). The skunk-specific sequons N216 and N607 were predominantly modified by tri-/tetra- and penta-antennary glycans, respectively.

Together, these findings demonstrate that species-specific gains, losses, and remodeling of ACE2 glycosylation sites generate distinct glycoform landscapes across mammals, further diversifying potential receptor-binding interfaces beyond those observed in human and cervid ACE2.

### Expression system–dependent remodeling of SARS-CoV-2 RBD glycoforms

LC–MS/MS analysis revealed comparable occupancy of the RBD *N*-glycosylation sites N331 and N343 between proteins expressed in 293F and CHO cells (Fig. 5a and Table S5). Consistent with the remodeling observed for ACE2, RBD glycoform landscapes also varied substantially between expression systems despite conserved site occupancy.

**Figure 5.**
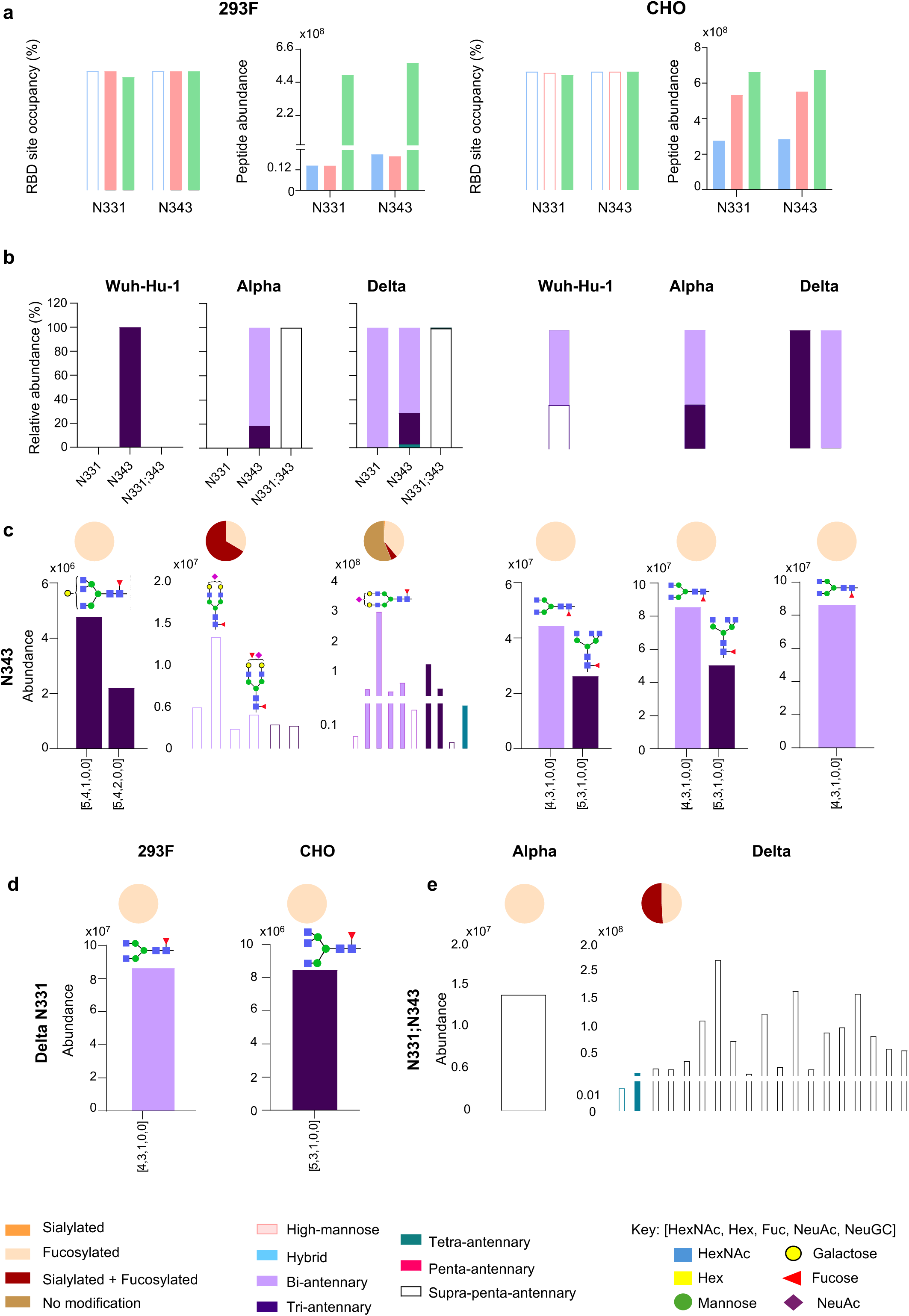
SARS-CoV-2 RBD glycoform landscapes vary across recombinant expression systems. Site occupancy (*left*) and peptide abundance (*right*) were calculated for each glycosylation site based on the ratio of deamidated sequon peptide abundance to total peptide abundance: (deamidated peptide)/(total peptide). The number of peptides detected is described in Table S5. **b**) Relative abundance of glycan classes detected at the N331/N343 glycosylation sites from Wuhan-Hu-1, Alpha, and Delta SARS-CoV-2 RBD proteins expressed in 293F or CHO cells. Glycoforms were grouped according to structural class, including high-mannose, hybrid, bi-antennary, tri-antennary, tetra-antennary, penta-antennary, and supra-antennary glycans. Relative abundances were calculated from the combined intensity of all glycoforms detected at the indicated position by LC–MS/MS. Total glycan abundance for each class is reported in Table S6. **c-e**) Site-specific glycoform distributions at SARS-CoV-2 RBD residue N343 (**c**), N331 (**d**) or both (**e**) were determined by LC–MS/MS for Wuhan-Hu-1, Alpha, and Delta RBDs expressed in 293F or CHO cells. The pie chart shows relative abundance of terminal glycan modifications. For glycopeptides containing both N331 and N343, glycan compositions were assigned at the glycopeptide level when individual site localization could not be resolved. Glycans were grouped according to structural features and composition. Glycan compositions are represented as [HexNAc; Hex; Fuc; NeuAc; NeuGc]. Y axis indicates relative glycoform abundance.

Overall, SARS-CoV-2 RBD proteins are consistently occupied by complex-type glycans across all variants and expression systems analyzed (Fig. 5b and Table S6). At N343, RBDs expressed in both 293F and CHO cells were occupied by bi- and tri-antennary glycans. However, sialylated glycoforms were detected exclusively in 293F-derived Alpha and Delta RBDs (Fig. 5c). N331-associated glycopeptides were observed only in the Delta RBD expressed in 293F and CHO cells, with bi-antennary and tri-antennary glycan compositions predominating, respectively (Fig. 5d). Analysis of the combined glycosylation profiles at N331 and N343 demonstrated an enrichment of supra-penta-antennary glycans in the Alpha and Delta RBDs produced in 293F cells (Fig. 5e). Thus, although RBD glycosylation site occupancy remained conserved, biosynthetic context substantially altered local glycoform complexity.

To determine whether these RBD glycoform patterns were preserved in the context of intact spike protein, we additionally analyzed the glycosylation profiles of Wuhan-Hu-1, Alpha, and Delta spike proteins expressed in CHO cells (Fig. S9 and Tables S7-S9). All spikes showed higher occupancy of high-mannose glycans at residues N122 and N234 within the S1 domain, as well as at N801 and N1074 within the S2 domain. In Wuhan-Hu-1 spike, N165 was also predominantly occupied by high-mannose glycans, whereas this site was below the limit of detection in Alpha and Delta spike proteins. Importantly, N331 and N343 within the RBD remained predominantly occupied by complex *N*-glycans in the context of the full-length spike protein, consistent with observations from isolated RBD preparations.

Together, these data demonstrate that biosynthetic context remodels RBD glycoform complexity and terminal modifications while largely preserving glycosylation-site occupancy.

### RBD deglycosylation uncovers variant- and host-dependent glycan contributions to ACE2 binding

To determine whether RBD glycans contribute directly to ACE2 interaction phenotypes, we enzymatically removed *N*-linked glycans from RBD proteins expressed in 293F or CHO cells (Figs. 6a, b). Successful deglycosylation was confirmed by SDS-PAGE and immunoblotting as evidenced by the reduction in apparent molecular mass for Wuhan-Hu-1, Alpha, and Delta RBDs following digestion.

**Figure 6.**
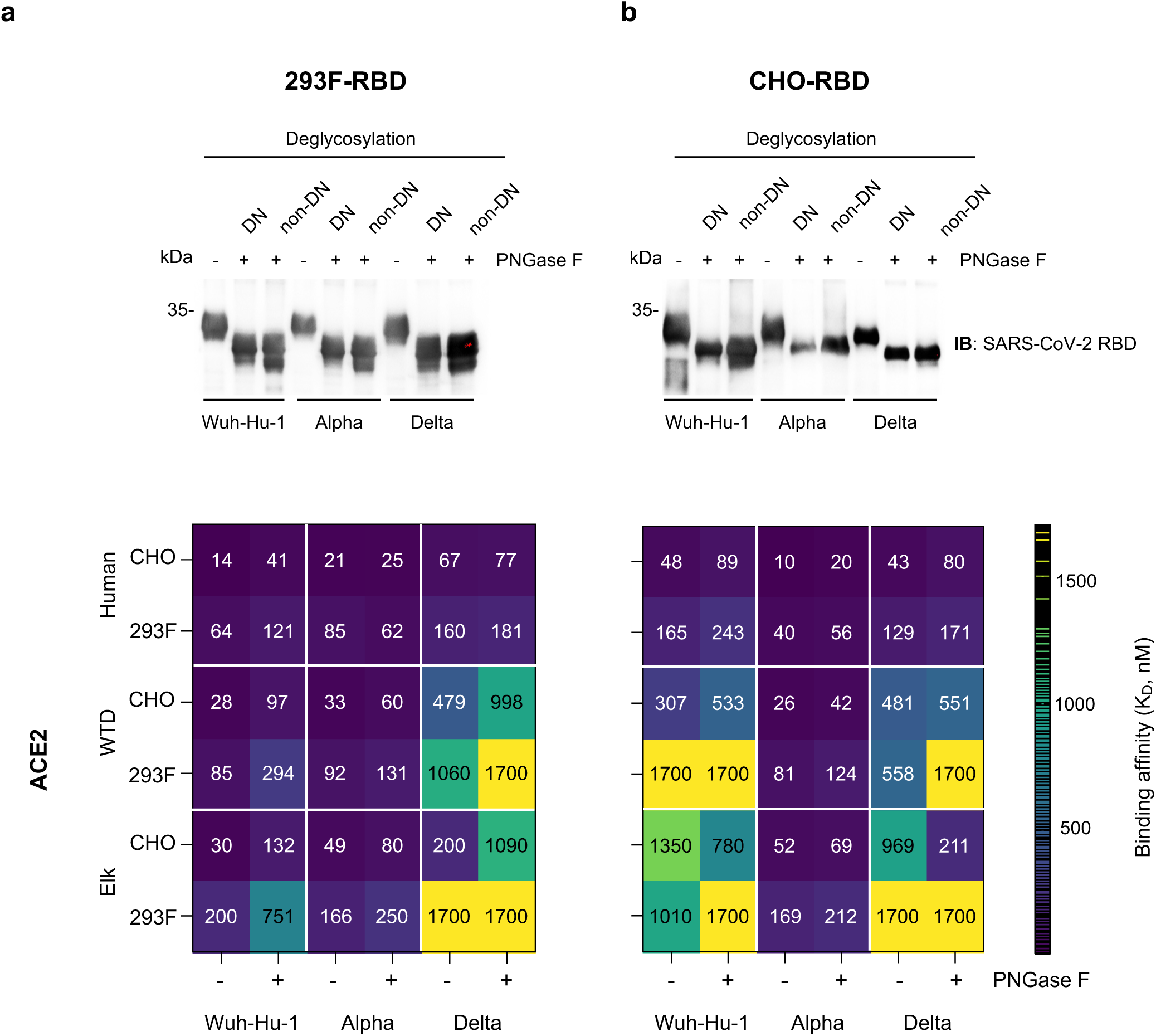
RBD deglycosylation differentially alters cervid ACE2 interaction phenotypes across viral variants. PNGase F-mediated deglycosylation of Wuhan-Hu-1, Alpha, and Delta RBD proteins expressed in 293F (a) or CHO (b) cells under non-denaturing conditions (non-DN). Deglycosylation was monitored by immunoblot analysis (*upper panel*). Untreated proteins and proteins deglycosylated under denaturing (DN) conditions were included as controls. Heatmap showing binding affinities between untreated or deglycosylated RBD proteins and human, WTD, or elk ACE2 proteins measured by BLI (*lower panel*). Human ACE2 was included as reference control. Representative sensograms are shown in Figs. S1 and S10, and kinetic parameters are summarized in Tables S2, S10 and S11.

Deglycosylation had little effect on interactions with human ACE2. In contrast, removal of RBD glycans altered binding to cervid ACE2 in a manner that depends on both the specific viral variant and expression system (Figs. 6, S10 and Tables S10-11).

Deglycosylation of Alpha RBD produced comparatively modest effects on binding to cervid ACE2, irrespective of the RBD expression system. In contrast, deglycosylation of 293F-derived Wuhan-Hu-1 RBD reduced binding affinity for cervid ACE2 expressed in either CHO or 293F cells, with approximately 3- to 4-fold increases in KD; removal of glycans from CHO-derived RBD produced divergent effects, slightly decreasing affinity for CHO-expressed WTD ACE2 while increasing affinity for CHO-expressed elk ACE2. Among the variants examined, Delta exhibited the greatest glycan-dependent effects. Removal of glycans from 293F-derived Delta RBD reduced binding to cervid ACE2 produced in both 293F and CHO cells (Figs. 6, S10, and Tables S10–S11). Notably, 293F-expressed Delta RBD contained a higher proportion of highly sialylated, multi-antennary glycans (Fig. 5), suggesting that sialylation may contribute to its expression system-dependent effects on cervid ACE2 binding. By contrast, deglycosylation of CHO-derived Delta RBD impaired binding to 293F-derived cervid ACE2, increased binding to CHO-expressed elk ACE2, and had no detectable effect on CHO-derived WTD ACE2.

Thus, these findings indicate that the contribution of RBD glycans to ACE2 engagement is both variant- and host-context dependent. Moreover, the differential effects observed across expression systems are consistent with a model in which glycoform-mediated modulation of ACE2–RBD interactions depends on the combined glycosylation states of both viral and host proteins rather than on either binding partner alone. Because enzymatic deglycosylation may also influence local RBD conformation, these findings do not distinguish direct glycan-mediated interactions from indirect structural effects.

## Discussion

A key determinant of SARS-CoV-2 cross-species transmission is the ability of the viral spike protein to bind non-human receptors. Given that WTD have emerged as a reservoir for the virus, understanding the viral and host factors that influence this interaction is crucial for assessing the risk of viral persistence, adaptation, and spillback into human populations. Although the role of *N*-linked glycans on both the SARS-CoV-2 spike protein and the ACE2 receptor has been extensively investigated, their contribution to SARS-CoV-2 recognition by non-human ACE2 receptors remains poorly understood. Here, we use distinct biosynthetic contexts to uncover the contribution of glycosylation to ACE2–RBD interactions, revealing that glycan-dependent effects on binding vary across host species and viral variants. Whereas human ACE2 interactions remained comparatively stable across expression systems, cervid ACE2 displayed pronounced sensitivity to both viral variants and glycoform context.

Studies examining the role of human ACE2 glycosylation in SARS-CoV-2 RBD binding have collectively demonstrated that *N*-linked glycosylation of ACE2 can modulate its binding affinity for the SARS-CoV-2 spike protein [21, 23, 24]. Interestingly, ACE2 orthologs exhibit both gains and losses of *N*-glycosylation sites relative to human ACE2 (Figs. 1 and S1), raising the possibility that these differences may influence binding to the SARS-CoV-2 RBD and, consequently, affect cross-species transmission. Accordingly, cervid, rat, and skunk ACE2 orthologs exhibited distinct glycoform landscapes, reflecting extensive species-dependent remodeling of site-specific glycosylation (Figs. 2, S2 and S7-8). Our previous report demonstrated that cervid ACE2 exhibits species and variant-dependent differences in RBD binding, with reduced affinity for the Wuhan-Hu-1 and Delta variants when both proteins were expressed in CHO cells [32]. Our findings reveal that glycoform remodeling can substantially alter ACE2–RBD interactions in a host- and variant-dependent manner, with particularly pronounced effects in cervid ACE2 backgrounds.

Differences in binding affinity between proteins produced in 293F and CHO cells were accompanied by substantial shifts in glycan abundance, branching, and terminal modification, especially at cervid ACE2 sites proximal to the ACE2-RBD interface. Interestingly, N53 and N90, which have been associated with enhanced and reduced ACE2-RBD binding [21, 24], respectively, exhibited marked glycosylation differences between hACE2 and cervid ACE2 (Figs. 2-4 and S2). Furthermore, differences in terminal glycan modifications between proteins expressed in 293F and CHO cells may be functionally relevant. Fc *N*-glycan fucosylation is known to modulate immunoglobulin G interactions with Fcγ receptors [35] and sialylated glycoforms introduce additional negative charge that could alter the local electrostatic environment at the ACE2–RBD interface, thereby stabilizing or destabilizing receptor engagement depending on the spatial arrangement of the glycans and surrounding residues [28, 36]. Consistent with this possibility, CHO-expressed cervid ACE2 exhibited increased binding to Delta RBD produced in 293F cells (Fig. 1), which contained a higher proportion of highly sialylated, multi-antennary glycans (Fig. 5). This pattern raises the possibility that sialylated RBD glycans may enhance receptor engagement when paired with cervid ACE2 bearing a comparatively lower abundance of negatively charged, sialylated glycans (Fig. S2).

Spike glycans contribute not only to immune evasion of the host immune response, but also to structural dynamics and receptor engagement [27, 37, 38]. Recent glycan remodeling studies further suggest that alterations in spike and RBD glycoform composition can directly influence ACE2 binding affinity and conformational dynamics [30, 39, 40]. Spike proteins from the Wuhan-Hu-1, Alpha, and Delta variants exhibited a predominance of complex glycans; however, consistent with previous reports, high-mannose *N*-glycans were enriched at sites N122, N234, N801, and N1074 [22, 41] (Fig. S9). Position N343 both in the context of the SARS-CoV-2 spike or expressed as the RBD alone showed complete occupancy by complex glycans (Figs. 5 and S9). Functionally, enzymatic deglycosylation of RBD glycans had minimal effects on binding to human ACE2 but substantially altered binding interactions with cervid ACE2, particularly for the Wuhan-Hu-1 and Delta variants (Figs. 6 and S10). Interestingly, loss of glycosylation at N343 has been suggested to trigger variant-dependent conformational change [42], underscoring the structural and functional importance of this glycan in modulating spike–ACE2 interactions. Because enzymatic deglycosylation may also alter local RBD conformation, the observed effects likely reflect both direct glycan-mediated interactions and glycan-dependent structural changes.

More broadly, comparative receptor-binding measurements are frequently used to infer host susceptibility, zoonotic risk, and viral adaptation. Our findings suggest that these interpretations may be sensitive to biosynthetic context, particularly when relatively modest differences in binding affinity are interpreted as biologically meaningful. Because recombinant proteins produced in different expression systems can exhibit substantially different glycoform landscapes, variation in protein production strategies may contribute to inconsistencies across studies and complicate comparisons between datasets. These effects may be especially relevant for wildlife receptor systems, where sequence-dependent glycosylation differences could amplify context-dependent binding profiles. Although CHO and 293F systems provide experimentally tractable models of glycoform heterogeneity, native ACE2 and spike glycosylation patterns are likely to vary across tissues and host species in vivo. Although the observed binding differences were associated with distinct glycoform landscapes, expression system-dependent differences in protein folding, processing, or stability may also contribute to the measured affinities.

Together, our findings identify combinatorial host and viral glycoform landscapes as a tunable layer of SARS-CoV-2 receptor recognition. By demonstrating that the effect of glycosylation depends on host species, viral variant, and the glycoform state of both binding partners, this work expands the molecular determinants of receptor compatibility beyond primary protein sequence. These findings also highlight the importance of biosynthetic context when interpreting recombinant receptor-binding measurements used to assess viral host range, adaptation, and cross-species transmission.

## Methods

### Protein expression and purification

The SARS-CoV-2 RBD (6×His/2×Strep-tagged) and ACE2 (6×His-tagged) proteins were expressed using the Expi-CHO or 293F system (Thermo Fisher Scientific). Briefly, cells were transiently transfected with plasmids encoding SARS-CoV-2 RBD or ACE2 using Expifectamine or ExpiFectamine 293 transfection kit (Thermo Scientific, A29129 or A14524, respectively). CHO cells were cultured for 10 days at 32°C following the manufacturer’s High Titer protocol. 293F cells were cultured for 3 days at 37°C. Supernatants were collected, passed through a 0.22 µm filter, and purified using HisPurTM Ni-NTA resin (Thermo Fisher Scientific, cat #88222). Vectors coding for SARS-CoV-2 RBD (6×His/2×Strep-tagged) and ACE2 (6xHis-tagged) have been described elsewhere [32].

### Biolayer interferometry (BLI) analysis

2×Strep-tagged RBD was immobilized onto a Streptavidin biosensor (Sartorius, cat# 18-5021) to a binding level of approximately 1.5-2 nm using Octet RED96e (Sartorius) in Octet kinetic buffer (Sartorius, cat# 18-1105). Serial dilutions of purified ACE2, ranging from 1.2 to 0.018 µM, were prepared in kinetic buffer, and binding interactions were measured by immersion of the biosensor into ACE2-containing wells. Association and dissociation curves were fitted using a 1:1 binding model in ForteBio Data Analysis v9.0.0.14 software (Sartorius).

### Deglycosylation and immunoblot

Wuhan-Hu-1, Alpha, and Delta RBD proteins expressed in 293F or CHO cells were treated with PNGase F (New England Biolabs, cat# P0704) under either non-denaturing or denaturing conditions for 24 h or 1 h at 37°C, respectively, following manufacturer’s instructions. RBD proteins treated under non-denaturing conditions were dialyzed in PBS for 24 h (Thermo Fisher Scientific, cat# 88405). Untreated and PNGase F-treated RBD proteins were mixed with Laemmli sample buffer (Bio-Rad, cat#1610747) for 10 min at 95°C, electrophoretically separated by SDS-PAGE and transferred onto a nitrocellulose membrane (Bio-Rad, cat # 1620115). Membranes were blocked with 5% non-fat milk, probed with anti-SARS-CoV-2 spike/RBD primary antibody (Sino Biological, cat # 40592-T62) followed by anti-rabbit-HRP secondary antibody (Thermo Fisher Scientific, cat# A16110), and visualized using SuperSignal^TM^ West Pico PLUS (Thermo Fisher Scientific, cat# 34577). Images were acquired using an iBright 1500 Imaging System (Thermo Fisher Scientific).

### LC-MS/MS sample preparation

Samples were diluted with ammonium bicarbonate (AMBIC, 50 mM) and sonicated in water bath for 1 min. Next, samples were reduced using dithiothreitol (5 mM) at 57°C with agitation at 800 rpm for 30 min. After samples were cooled, alkylation was performed with iodoacetamide (10 mM) in the dark at ambient temperature with agitation at 800 rpm for 30 min. Samples were then digested with LC-MS grade trypsin (1:30 w/w) at 37°C with agitation at 800 rpm, O/N (∼16 h). Digestion was terminated with the addition of 1% formic acid (FA) and samples were dried via vacuum centrifugation. Samples were then reconstituted in 0.1% FA and desalted using Sep-Pak C18 SPE 50 mg cartridges in following manufacturer’s instructions and dried with vacuum centrifugation.

An aliquot of each sample (10% v/v) was dissolved in AMBIC (25 mM) and digested with peptide N-glycosidase F enzyme (PNGase F; Promega Corporation, 1:20 w/w) at 37°C with agitation at 800 rpm, O/N (∼16 h). Aliquots were dried via vacuum centrifugation and reconstituted in 2% acetonitrile (ACN)/0.1% Trifluoracetic acid (TFA) and cleaned using Pierce C-18 spin columns (Thermo Scientific) in accordance with manufacturer’s recommendations.

Glycopeptides in the remaining 90% of each sample were reconstituted in 80% acetonitrile/1% TFA and enriched using iSPE-HILIC 25 mg enrichment columns (HILICON) following manufacturer’s instructions. Samples were reconstituted in mobile phase A (2% ACN/0.1% FA) prior to LC-MS analysis.

### LC-MS Acquisition

Peptides were analyzed by reverse-phase nanoflow liquid chromatography using an EASY-nLC 1200 system coupled to an Orbitrap Exploris 480 mass spectrometer (Thermo Fisher Scientific). Samples were briefly loaded onto a trap column (Acclaim PepMap 100 C18, 3 µm, 75 µm × 70 mm) and separated on an analytical column (EASY-Spray C18, 2 µm, 75 µm × 50 mm).

Deglycosylated peptides were eluted over a 120 min gradient at a flow rate of 250 nL/min, consisting of 2– 30% mobile phase B (80% acetonitrile, 0.1% formic acid) over 87 min, followed by 30–60% over 8 min. Mass spectrometry was performed in positive ion mode with a spray voltage of 2.5 kV and a capillary temperature of 275°C. Data were acquired using data-dependent acquisition (DDA). Full MS scans were collected at 60,000 resolution (FWHM), scan range of 350-1400 m/z, 1 microscan per spectrum, with a maximum injection time of 25 ms. The top 20 most abundant precursor ions (charge states 2–6) were selected for higher-energy collisional dissociation (HCD) and analyzed at 15,000 resolution, isolation window 0.7 m/z, with a maximum injection time of 60 ms, and NCE 30.

Glycosylated peptides were eluted over a 120 min gradient at a flow rate of 250 nL/min, consisting of 2– 40% mobile phase B (80% acetonitrile, 0.1% formic acid) over 95 min. Mass spectrometry was performed in positive ion mode with a spray voltage of 2.5 kV and a capillary temperature of 275°C. Data were acquired using data-dependent acquisition (DDA). Full MS scans were collected at 60,000 resolution (FWHM), scan range of 350-2000 m/z, 1 microscan per spectrum, with a maximum injection time of 90 ms. The top 20 most abundant precursor ions (charge states 2–8) were selected for tandem mass and were acquired with resolution 30,000, maximum injection time 90 ms, isolation window 1.2 m/z, and NCE 27, 35.

### Data Analysis

Deglycosylated peptide raw files were processed using Peaks Studio v12 (Bioinformatics Solutions) against databases consisting of the relevant expression host proteome supplemented with viral protein sequences and common contaminants. For human-derived samples, the UniProt reviewed (Swiss-Prot) human proteome database (downloaded December 16, 2024) was used. For CHO-derived samples, the UniProt *Cricetulus griseus* reference proteome (downloaded February 5, 2025) was used. Search parameters included a precursor mass tolerance of 10 ppm and a fragment mass tolerance of 0.02 Da. Trypsin specificity was applied with up to three missed cleavages allowed. Carbamidomethylation of cysteine was set as a fixed modification. Variable modifications include methionine oxidation, lysine acetylation, phosphorylation of serine/threonine/tyrosine, and arginine deamidation, with a maximum of 3 variable modifications per peptide. Peptide spectral match was set to <1% false discovery rate (FDR) and protein identification required at least 2 unique peptides.

Enriched glycopeptides were assigned using GlycReSoft v0.4.25 native client. The GlycReSoft default combinatorial N-glycan search space specified for human or non-human mammalian species was used. The protein search space included the 10 most abundant proteins in the sample in a FASTA format. For ACE2, 3 missed cleavages, semi-specific tryptic digest, and 1 glycosylation/peptide were specified. For assignment of RBD peptides for which two sequons were present, the protein search space was limited to the target sequence. Because N331 and N343 can occur within the same glycopeptide, unambiguous localization of individual N-glycans to these sites was not always possible. Accordingly, glycoform compositions were interpreted at the glycopeptide level when site-specific assignments could not be resolved.

### Glycan structures

Glycan structures were inferred based on experimental data, presence in GlyConnect (https://glyconnect.expasy.org/all) and Gnome (https://gnome.glyomics.org/) glycan databases.

## Data availability

GenBank accession numbers of ACE2 and SARS-CoV-2 sequences used in this study are described in Supplementary Table S1. Affinity constant (K_D_) data are provided in Supplementary Tables S2, S10, and S11. All data supporting the findings of this study are available within the article and its supplementary materials. For additional information, please contact the corresponding author.

## Acknowledgment

This project was funded by USDA-APHIS Cooperative Agreement AP22WSNWRC00C068. The findings and conclusions in this report are those of the authors and do not necessarily represent the official position of the U.S. Government.

