## Supplementary Information Tables S1-S11, Figures S1-S10 for "Combinatorial host and viral glycoform landscapes tune SARS-CoV-2 receptor recognition"

#### Combinatorial glycoform landscapes tune SARS-CoV-2 RBD–ACE2 binding across hosts and variants

**Author Affiliation**
[1]NextGen Center for Influenza and Emerging Infectious Diseases, University of Missouri, Columbia, MO 65211 USA; [2]Department of Molecular Microbiology and Immunology, School of Medicine, University of Missouri, Columbia, MO 65211 USA; [3]Bond Life Sciences Center, University of Missouri, Columbia, MO 65211 USA; [4]Department of Biochemistry & Cell Biology, Center for Biomedical Mass Spectrometry, Chobanian & Avedisian School of Medicine, Boston University, Boston, MA, 02118 USA; [5]Department of Pathobiology and Integrative Biomedical Sciences, College of Veterinary Medicine, University of Missouri, Columbia, MO 65211 USA; [6]Department of BioSciences, Rice University, Houston, TX 77251, USA; [7]USDA APHIS Wildlife Services, Wildlife Disease Diagnostic Laboratory, Fort Collins, CO, 80521 USA; [8]Department of Electrical Engineering & Computer Science, College of Engineering, University of Missouri, Columbia, MO 65211 USA.

*Correspondence: Dr. Xiu-Feng Wan, wanx@missouri.edu or Dr. Jeffrey Chandler jeffrey.c.chandler@usda.gov.

### List of supplementary tables

**Table S1.** Accession numbers for ACE2 and RBD sequences used in this study.

| Host species or virus name | Accession No | Genetic clade/VOC |
| --- | --- | --- |
| ACE2 | | |
| *Homo sapiens* | NM_001371415.1 | N/A |
| *Odocoileus virginianus* | XM_070462634 | N/A |
| *Cervus canadensis* | XM_043458543.1 | N/A |
| *Rattus norvegicus* | AAW78017.1 | N/A |
| *Mephitis mephitis* | PX804533[*] | N/A |
| Spike/Receptor binding domain (RBD) | | |
| SARS-CoV-2 | WJD58637.1 | B.1.1.7/Alpha |
| SARS-CoV-2 | MZ344999.1 | B.1.351/Beta |
| SARS-CoV-2 | PP697339.1 | P.1: /Gamma |
| SARS-CoV-2 | QYJ31583 | B.1.617.2/Delta |
| SARS-CoV-2 | PP830868.1 | XBB1.5/Omicron |

Sequences obtained from GeneBank. (*) Sequence generated in [1]. N/A: not applicable

**Table S2**. Binding affinities values of SARS-CoV-2 RBDs against human, elk or WTD ACE2 orthologs by BLI

| | | Wuhan-Hu-1 | Alpha | Delta |
| --- | --- | --- | --- | --- |
| Protein source | ACE2 ID | Binding affinity ($K_D$, nM) | | |
| CHO x CHO[*] | Human | 48 (0.9) | 10 (0.5) | 43 (0.5) |
| | Elk | 1350 (32.2) | 52 (0.6) | 969 (18.4) |
| | WTD | 307 (7.2) | 26 (0.3) | 481 (0.9) |
| 293F x 293F | Human | 64 (0.7) | 85 (0.9) | 160 (1.9) |
| | Elk | 200 (5.0) | 166 (1.7) | >1500 (100.2) |
| | WTD | 85 (0.9) | 92 (0.9) | 1060 (222.0) |
| $CHO^{ACE2}$ x $293F^{RBD}$ | Human | 14 (0.2) | 21 (0.2) | 67 (0.7) |
| | Elk | 30 (0.4) | 49 (0.5) | 200 (16.6) |
| | WTD | 28 (0.4) | 33 (0.3) | 479 (31.5) |
| $293F^{ACE2}$ x $CHO^{RBD}$ | Human | 165 (2.1) | 40 (0.9) | 129 (1.4) |
| | Elk | 1010 (98) | 169 (2.0) | >1500 (38) |
| | WTD | >1500 (139) | 81 (0.9) | 558 (12.4) |

Seven serial dilutions of purified ACE2 (1.2 μM to 0.019 μM) were used for binding analysis. Dissociation constants ($K_D$) were obtained by global kinetic fitting of the BLI sensorgrams, and the associated uncertainties ($\Delta K_D$) are reported in parentheses. $\Delta K_D$ represents the propagated standard error, calculated from the uncertainties in the association ($k_{on}$) and dissociation ($k_{dis}$) rate constants as follows: $\Delta KD = KD\sqrt{\left(\frac{\Delta K_{on}}{K_{on}}\right)^2 + \left(\frac{\Delta k_{dis}}{k_{dis}}\right)^2}$

(*) Data reported on [2].

**Table S3**. Number of glycopeptides identified for each ACE2 N-glycosylation site across expression systems and species.

| | | *N*-glycosylation sites | | | | | |
|---|---|---|---|---|---|---|---|
| | | N53 | N90 | N103 | N322 | N432 | N546 |
| 293F | Human | 4 | 50 | 66 | 73 | 34 | 22 |
| | WTD | 16 | 10 | n/a | n/a | 8 | 4 |
| | Elk | 74 | 52 | n/a | n/a | 21 | 12 |
| CHO | Human | 6 | 7 | 5 | 59 | 12 | 3 |
| | WTD | 4 | 17 | n/a | n/a | 13 | 8 |
| | Elk | 14 | 18 | n/a | n/a | 13 | 3 |

n/a: not applicable

**Table S4.** Abundance of glycan classes in ACE2 orthologs across expression systems and species.

| | | | Glycan class | | | | | | |
| --- | --- | --- | --- | --- | --- | --- | --- | --- | --- |
| Source | ACE2 | Sequon | High mannose | Hybrid | Bi-antennary | Tri-antennary | Tetra-antennary | Penta-antennary | Supra-Penta-antennary |
| 293F | Human | N53 | - | - | - | 4.68E+07 | - | - | - |
| | | N90 | 2.90e+08 | 6.44e+09 | 3.09e+10 | 1.82e+10 | 6.38e+09 | 2.39e+10 | 9.46e+09 |
| | | N103 | 3.08e+07 | 8.62e+09 | 8.74e+10 | 3.08e+10 | 3.86e+08 | 4.40e+09 | 2.17e+09 |
| | | N322 | - | - | - | 3.09e+07 | - | - | - |
| | | N432 | - | - | 7.72e+08 | 3.82e+08 | 9.69e+07 | - | - |
| | | N546 | - | 7.60e+07 | 9.17e+08 | 2.42e+08 | - | - | - |
| | WTD | N53 | 1.17e+07 | 2.71e+06 | 1.64e+10 | 2.16e+10 | 4.43e+09 | 2.48e+08 | - |
| | | N90 | - | 3.98e+07 | 2.21e+10 | 1.41e+10 | 2.75e+09 | 3.80e+08 | - |
| | | N103 | n/a | | | | | | |
| | | N322 | n/a | | | | | | |
| | | N432 | - | - | - | 3.72e+06 | 1.94e+09 | - | - |
| | | N546 | - | - | 3.82e+09 | 1.17e+10 | 4.10e+10 | 5.54e+09 | 5.79e+08 |
| | Elk | N53 | 1.68e+08 | - | 4.08e+10 | 4.94e+10 | 1.22e+10 | 3.72e+09 | - |
| | | N90 | - | 9.83e+09 | 3.51e+10 | 4.30e+10 | 6.23e+09 | 9.21e+06 | - |
| | | N103 | n/a | | | | | | |
| | | N322 | n/a | | | | | | |
| | | N432 | - | - | - | - | 2.45e+08 | 3.84e+07 | - |
| | | N546 | - | - | 2.58e+08 | 6.43e+08 | 1.67e+09 | 5.46e+08 | 4.60e+07 |
| CHO | Human | N53 | - | - | 1.61e+08 | 6.40e+08 | 9.55e+07 | - | 3.02e+08 |
| | | N90 | 8.45e+08 | 2.96e+09 | 1.39e+10 | 1.00e+10 | 4.96e+09 | 1.09e+09 | 1.04e+08 |
| | | N103 | 1.62e+09 | 7.89e+08 | 4.60e+10 | 5.85e+09 | 8.77e+08 | 1.41e+09 | 4.92e+07 |
| | | N322 | 2.52e+08 | 2.43e+08 | 7.97e+08 | 5.07e+09 | 1.81e+09 | 7.65e+08 | - |
| | | N432 | 3.79e+08 | 4.43e+07 | 3.07e+09 | 7.06e+09 | 1.01e+09 | 9.88e+07 | 2.19e+08 |
| | | N546 | 1.55e+09 | 1.95e+09 | 3.43e+08 | 1.44e+07 | - | - | - |
| | WTD | N53 | 4.50e+07 | - | 9.99e+06 | 8.13e+08 | - | - | - |
| | | N90 | 2.00e+08 | 6.20e+08 | 6.99e+09 | 2.26e+09 | 7.53e+08 | 1.70e+07 | - |
| | | N103 | n/a | | | | | | |
| | | N322 | n/a | | | | | | |
| | | N432 | - | - | - | - | - | - | - |
| | | N546 | - | - | - | - | - | - | - |
| | Elk | N53 | 1.54e+08 | 4.81e+08 | 2.42e+09 | 1.84e+10 | - | - | - |
| | | N90 | 4.03e+09 | 5.99e+09 | 1.39e+10 | 5.97e+09 | 1.20e+10 | 1.33e+08 | - |
| | | N103 | n/a | | | | | | |
| | | N322 | n/a | | | | | | |
| | | N432 | - | - | 1.53e+09 | 3.12e+09 | 2.17e+08 | - | - |
| | | N546 | - | - | 8.82E+07 | 3.99E+08 | - | - | - |

n/a: not applicable

**Table S5**. Number of glycopeptides identified for each SARS-CoV-2 RBD N-glycosylation site across expression systems and SARS-CoV-2 variants.

| | | *N*-glycosylation sites | | |
|---|---|---|---|---|
| Source | RBD | N331 | N343 | N331;N343 |
| 293F | Wuh-Hu-1 | 9 | 14 | - |
| | Alpha | 11 | 15 | - |
| | Delta | 23 | 33 | - |
| CHO | Wuh-Hu-1 | 15 | 21 | - |
| | Alpha | 13 | 18 | - |
| | Delta | 17 | 22 | - |

**Table S6.** Abundance of glycan classes in SARS-CoV-2 RBD across expression systems and Wuhan-Hu-1 and variants.

| | | | Glycan class | | | | | | |
|---|---|---|---|---|---|---|---|---|---|
| Source | RBD | Sequon | High mannose | Hybrid | Bi-antennary | Tri-antennary | Tetra-antennary | Penta-antennary | Supra-penta-antennary |
| 293F | Wuh-Hu-1 | N331 | - | - | - | - | - | - | - |
| | | N343 | - | - | - | 6.98e+06 | - | - | - |
| | | N331; 343 | - | - | - | - | - | - | - |
| | Alpha | N331 | - | - | 2.67e+06 | - | - | - | - |
| | | N343 | - | - | 2.49e+07 | 5.64e+06 | - | - | - |
| | | N331; 343 | - | - | - | - | - | - | 1.40e+07 |
| | Delta | N331 | - | - | 8.62e+07 | - | - | - | - |
| | | N343 | - | - | 4.62e+08 | 1.71e+08 | 1.88e+07 | - | - |
| | | N331; 343 | - | - | - | - | 9.24e+06 | - | 1.30e+09 |
| CHO | Wuh-Hu-1 | N331 | - | - | - | - | - | - | - |
| | | N343 | - | - | - | 4.43e+07 | 2.61e+07 | - | - |
| | | N331; 343 | - | - | - | - | - | - | - |
| | Alpha | N331 | - | - | - | - | - | - | - |
| | | N343 | - | - | 8.53e+07 | 5.04e+07 | - | - | - |
| | | N331; 343 | - | - | - | - | - | - | - |
| | Delta | N331 | - | - | - | 8.44e+06 | - | - | - |
| | | N343 | - | - | 8.62e+07 | - | - | - | - |
| | | N331; 343 | - | - | - | - | - | - | - |

**Table S7**. Abundance of glycan classes across SARS-CoV-2 Wuh-Hu-1 spike expressed in CHO cells

| | Glycan class | | | | | | |
|---|---|---|---|---|---|---|---|
| Sequon | High mannose | Hybrid | Bi-antennary | Tri-antennary | Tetra-antennary | Penta-antennary | Supra-penta-antennary |
| N61;74 | - | - | - | 1.37e+008 | 3.82e+008 | 2.54e+008 | 1.65e+007 |
| N122 | 1.94e+009 | 4.1e+008 | 2.74e+008 | 8.03e+006 | - | 3.24e+007 | - |
| N149 | - | - | - | - | - | - | - |
| N165 | 7.10e+006 | - | - | - | - | - | - |
| N234 | 4.63e+009 | - | 4.93e+008 | 8.41e+008 | - | 1.34e+008 | 1.26e+007 |
| N282 | 9.57e+007 | 3.83e+008 | 4.25e+008 | 1.33e+009 | 3.74e+007 | 7.34e+008 | - |
| N331;343 | - | - | 6.74e+008 | 7.48e+008 | 1.38e+009 | 8.31e+008 | 1.7e+009 |
| N616 | - | - | - | - | - | - | - |
| N657 | - | - | - | - | - | - | - |
| N801 | 8.74e+009 | 8.65e+007 | 2.98e+007 | - | - | - | - |
| N1074 | 1.69e+009 | 8.31e+007 | 1.33e+007 | 3.28e+006 | - | - | - |
| N1098 | 4.72e+008 | 4.71e+008 | 3.53e+008 | 6.78e+007 | - | - | - |
| N1158;1173 | 2.42e+007 | - | 1.36e+008 | 2.28e+008 | 2.52e+008 | 1.42e+007 | 5.35e+006 |
| N1194 | 1.58e+008 | 1.25e+007 | 2.6e+008 | 1.67e+009 | 9.9e+009 | 9.89e+007 | 3.34e+008 |

**Table S8**. Abundance of glycan classes across SARS-CoV-2 Alpha spike expressed in CHO cells

| | Glycan class | | | | | | |
|---|---|---|---|---|---|---|---|
| Sequon | High mannose | Hybrid | Bi-antennary | Tri-antennary | Tetra-antennary | Penta-antennary | Supra-penta-antennary |
| N61;74 | - | - | - | - | - | - | - |
| N122 | 1.2e+009 | 5.27e+008 | 5.93e+008 | 1.1e+008 | - | - | - |
| N149 | - | - | 3.47e+006 | - | - | - | - |
| N165 | - | - | - | - | - | - | - |
| N234 | 2.88e+009 | 6.73e+006 | 3.43e+008 | 2.28e+009 | 5.19e+007 | 3.03e+007 | 5.73e+007 |
| N282 | 7.2e+008 | 2.37e+008 | 1.09e+008 | 7.38e+008 | 6.62e+007 | - | - |
| N343 | - | - | - | - | 1.27e+008 | 2.48e+008 | 1.38e+008 |
| N616 | - | - | - | - | - | - | - |
| N657 | - | - | - | - | - | - | - |
| N801 | 3.28e+009 | 1.43e+007 | - | - | - | - | - |
| N1074 | 4.3e+008 | 5.67e+006 | - | - | - | - | - |
| N1098 | 6.56e+008 | 2.42e+008 | 6.89e+007 | 1.72e+007 | 3.27e+006 | - | - |
| N1158;1173 | - | - | 3.05e+007 | 6.10e+006 | - | - | - |
| N1194 | 3.13e+007 | - | 4.9e+007 | 6.09e+008 | 4.11e+009 | 6.61e+007 | - |

**Table S9**. Abundance of glycan classes across SARS-CoV-2 Delta spike expressed in CHO cells

| | Glycan class | | | | | | |
|---|---|---|---|---|---|---|---|
| Sequon | High mannose | Hybrid | Bi-antennary | Tri-antennary | Tetra-antennary | Penta-antennary | Supra-penta-antennary |
| N61;74 | - | - | 5.37e+006 | 3.21e+008 | 1.26e+009 | 3.52e+008 | 5.82e+007 |
| N122 | 6.59e+009 | 2.3e+008 | 3.12e+007 | 1.48e+007 | - | - | 2.42e+007 |
| N149 | - | - | - | - | - | - | - |
| N165 | - | - | - | - | - | - | - |
| N234 | 4.03e+009 | - | 1.57e+008 | 1.11e+008 | - | 1.09e+008 | 2.11e+007 |
| N282 | 4.86e+008 | 6.83e+008 | 1.55e+009 | 2.2e+009 | 8.56e+006 | 2.83e+008 | - |
| N331;343 | - | - | 7.75e+008 | 1.34e+009 | 2.2e+009 | 1.47e+009 | 1.86e+009 |
| N343 | - | - | - | - | 1.06e+008 | - | 3.78e+007 |
| N616 | - | - | - | - | - | - | - |
| N657 | 1.7e+008 | - | 2.07e+009 | 3.64e+007 | - | - | - |
| N801 | 1.31e+010 | 1.88e+008 | 2.18e+007 | - | - | - | - |
| N1074 | 1.36e+009 | 3.96e+007 | - | - | - | - | - |
| N1098 | 8.85e+008 | 8.56e+008 | 5.51e+008 | 1.28e+008 | 1.75e+007 | - | - |
| N1158;1173 | 1.23e+007 | - | 7.03e+007 | 5.31e+007 | 2.33e+008 | - | - |
| N1194 | 2.11e+007 | - | 9.23e+007 | 1.34e+009 | 1.04e+010 | 3e+008 | - |

**Table S10**. Binding affinities values of deglycosylated SARS-CoV-2 RBDs expressed in 293F cells against human, elk or WTD ACE2 orthologs by BLI

| | | Wuhan-Hu-1 | Alpha | Delta |
|---|---|---|---|---|
| ACE2 source | ACE2 ID | Binding affinity ($K_D$, nM) | | |
| CHO | Human | 41 (0.5) | 25 (0.4) | 77 (1.2) |
| | Elk | 132 (3.2) | 80 (0.7) | 1090 (29) |
| | WTD | 97 (1.5) | 60 (0.6) | 998 (57) |
| 293F | Human | 121 (2.7) | 62 (0.9) | 181 (2.4) |
| | Elk | 751 (63) | 250 (2.0) | >1500 |
| | WTD | 294 (10.0) | 131 (0.9) | >1500 |

Five serial dilutions of purified ACE2 (1.2 μM to 0.075 μM) were used for binding analysis. Dissociation constants ($K_D$) were obtained by global kinetic fitting of the BLI sensorgrams, and the associated uncertainties ($\Delta K_D$) are reported in parentheses. $\Delta K_D$ represents the propagated standard error, calculated from the uncertainties in the association ($k_{on}$) and dissociation ($k_{dis}$) rate constants as follows: $\Delta KD = KD\sqrt{\left(\frac{\Delta K_{on}}{K_{on}}\right)^2 + \left(\frac{\Delta k_{dis}}{k_{dis}}\right)^2}$

**Table S11**. Binding affinities values of deglycosylated SARS-CoV-2 RBDs expressed in CHO cells against human, elk or WTD ACE2 orthologs by BLI

| | | Wuhan-Hu-1 | Alpha | Delta |
|---|---|---|---|---|
| ACE2 source | ACE2 ID | Binding affinity ($K_D$, nM) | | |
| CHO | Human | 89 (0.9) | 20 (0.4) | 80 (0.8) |
| | Elk | 780 (9) | 69 (0.7) | 211 (12) |
| | WTD | 533 (0.9) | 42 (0.5) | 551 (11.8) |
| 293F | Human | 243 (4) | 56 (1.4) | 171 (2.3) |
| | Elk | >1500 | 212 (2.8) | >1500 |
| | WTD | >1500 | 124 (1.1) | >1500 |

Five serial dilutions of purified ACE2 (1.2 μM to 0.075 μM) were used for binding analysis. Dissociation constants ($K_D$) were obtained by global kinetic fitting of the BLI sensorgrams, and the associated uncertainties ($\Delta K_D$) are reported in parentheses. $\Delta K_D$ represents the propagated standard error, calculated from the uncertainties in the association ($k_{on}$) and dissociation ($k_{dis}$) rate constants as follows: $\Delta KD = KD\sqrt{\left(\frac{\Delta K_{on}}{K_{on}}\right)^2 + \left(\frac{\Delta k_{dis}}{k_{dis}}\right)^2}$

### List of supplementary Figures

**Fig. S1. Biosynthetic context differentially alters ACE2–RBD interaction phenotypes across host species and variants. a**) Comparison of ACE2 *N*-glycosylation sites. Rat ACE2 carries additional sequons at N82 and N299, while skunk ACE2 contains unique sequons at N216 and N607. Asparagine residue (N) colored in red indicates a non-functional glycosylation position due to the absence of the consensus $Asn^{(N)}$-X-$Ser^{(S)}$/$Thr^{(T)}$ motif. Human ACE2 was used as the reference for residue numbering. **b**) Representative bio-layer interferometry (BLI) sensorgrams showing interactions between human, white-tailed deer (WTD), or elk ACE2 proteins and Wuhan-Hu-1, Alpha, or Delta SARS-CoV-2 RBDs. Kinetic data were globally fitted to a 1:1 binding model with fit curves represented as dash lines. RBD and ACE2 proteins expressed in CHO cells are shown in red, proteins expressed in 293F cells in blue, and mixed-expression-system combinations in brown. Multiple analyte concentrations are represented by varying line intensities. Kinetic parameters are summarized in Table S2.

**Figure S2. ACE2 *N*-glycan terminal modifications are shaped by species and biosynthetic context.** Relative abundance of glycan N-terminal modifications across ACE2 from human, WTD, elk, rat and skunk ACE2 proteins expressed in 293F or CHO cells. Glycoforms were grouped in sialylated, fucosylated, dual-modified (sialylated + fucosylated) or not modified glycans. Relative abundances were calculated from the combined intensity of all glycoforms detected at each glycosylation site by LC–MS/MS. n/a: not applicable. ND: not detected. Rat and skunk ACE2 proteins were only expressed in CHO cells.

**Figure S3**. **Comparison of site-specific glycoform distribution at the ACE2 N432 sequon**. Glycosylation profile of human, WTD or elk ACE2 proteins expressed in 293F or CHO cells were determined by LC–MS/MS. Glycans were grouped according to structural features and composition. The pie chart shows relative abundance of terminal glycan modifications. Glycan compositions are represented as [HexNAc; Hex; Fuc; NeuAc; NeuGc].

**Figure S4. Comparison of site-specific glycoform distribution at the ACE2 N546 sequon.** Glycosylation profile of human, WTD or elk ACE2 proteins expressed in 293F or CHO cells were determined by LC–MS/MS. Glycans were grouped according to structural features and composition. The pie chart shows relative abundance of terminal glycan modifications. Glycan compositions are represented as [HexNAc; Hex; Fuc; NeuAc; NeuGc].

**Figure S5. Site-specific glycoform distribution at hACE2 N103 and N322 sequons**. Glycosylation profile of hACE2 proteins expressed in 293F or CHO cells were determined by LC–MS/MS. Glycans were grouped according to structural features and composition. The pie chart shows relative abundance of terminal glycan modifications. Glycan compositions are represented as [HexNAc; Hex; Fuc; NeuAc; NeuGc].

**Figure S6. Expression system–dependent glycoform distributions at the cervid-specific ACE2 N299 sequon. a)** Site-specific glycoform distributions at ACE2 residue N299 from white-tailed deer (WTD) and elk ACE2 proteins expressed in 293F or CHO cells, determined by LC–MS/MS. Glycans were grouped according to structural features and composition. The pie chart shows relative abundance of terminal glycan modifications. Glycan compositions are represented as [HexNAc; Hex; Fuc; NeuAc; NeuGc]. **b)** Relative abundance of glycan classes calculated from the combined abundance of all glycoforms detected at the indicated position. ND: not detected.

**Figure S7. Site-specific glycosylation profile of rat ACE2. a)** Site-specific glycoform distributions at ACE2 were determined by LC-MS/MS. Glycans were grouped according to structural features and composition. The pie chart shows relative abundance of terminal glycan modifications. Glycan compositions are represented as [HexNAc; Hex; Fuc; NeuAc; NeuGc]. **b**) Relative abundance of glycan classes calculated from the combined abundance of all glycoforms detected at the indicated position.

**Figure S8. Site-specific glycosylation profile of skunk ACE2. a)** Site-specific glycoform distributions at ACE2 were determined by LC-MS/MS. Glycans were grouped according to structural features and composition. The pie chart shows relative abundance of terminal glycan modifications. Glycan compositions are represented as [HexNAc; Hex; Fuc; NeuAc; NeuGc]. **b**) Relative abundance of glycan classes calculated from the combined abundance of all glycoforms detected at the indicated position.

**Figure. S9. *N*-glycan composition of SARS-CoV-2 spike**. Relative abundance of glycan classes detected at individual N-glycosylation sites from Wuh-Hu-1, Alpha and Delta spike proteins expressed in CHO cells. Relative abundances were calculated from the combined intensity of all glycoforms detected at each glycosylation site by LC–MS/MS. Absolute abundance values are presented in Table S7-S9.

**Figure. S10**. **Binding affinity between deglycosylated SARS-CoV-2 RBD and human, WTD or elk ACE2**. Representative bio-layer interferometry (BLI) sensorgrams between ACE2 produced in 293F (*left*) or CHO (*right*) and deglycosylated RBDs. Sensograms are shown with multiple analyte concentrations represented by different line intensities. Kinetic data were globally fitted to a 1:1 binding model with fit curves represented as dash lines. Kinetic parameters are summarized in Table S10 and S11.

### Fig. S1

**a**

| | *N*-glycosylation sites | | | | | | | | | |
|---|---|---|---|---|---|---|---|---|---|---|
| ACE2 | 53 | 82 | 90 | 103 | 216 | 299 | 322 | 432 | 546 | 607 |
| Human | N | M | N | N | D | D | N | N | N | S |
| WTD | ▪ | T | ▪ | S | D | N | H | ▪ | ▪ | ▪ |
| Elk | ▪ | T | ▪ | S | D | N | H | ▪ | ▪ | ▪ |
| Rat | ▪ | N | ▪ | S | N | N | Q | ▪ | ▪ | ▪ |
| Skunk | ▪ | T | ▪ | S | N | N | N | ▪ | ▪ | N |

**b**

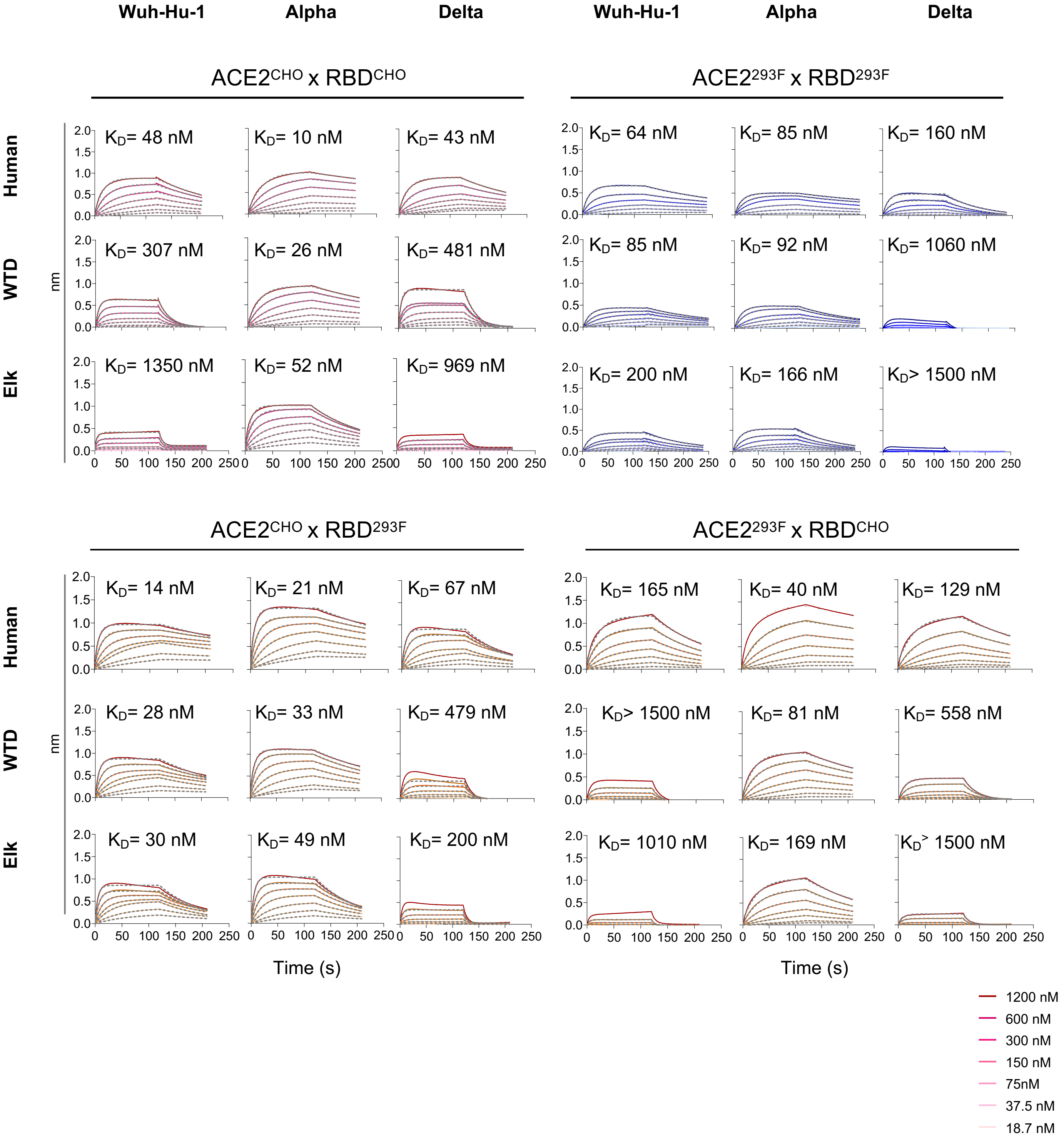

### Fig. S2

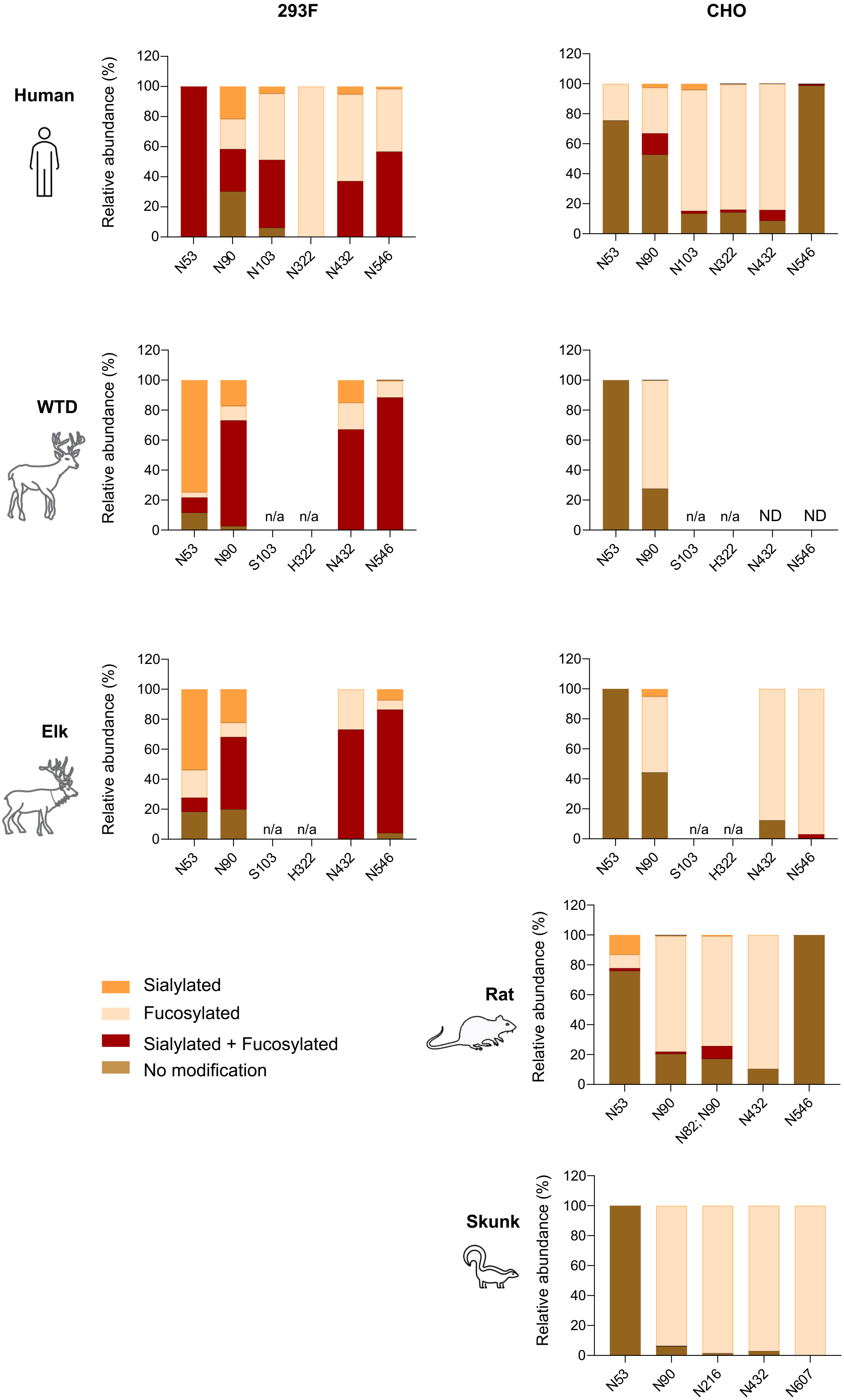

293F
CHO
Human
Relative abundance (%)
0 20 40 60 80 100 120
N53 N90 N103 N322 N432 N546
0 20 40 60 80 100 120
N53 N90 N103 N322 N432 N546
WTD
Relative abundance (%)
0 20 40 60 80 100 120
n/a n/a
N53 N90 S103 H322 N432 N546
0 20 40 60 80 100 120
n/a n/a ND ND
N53 N90 S103 H322 N432 N546
Elk
Relative abundance (%)
0 20 40 60 80 100 120
n/a n/a
N53 N90 S103 H322 N432 N546
0 20 40 60 80 100 120
n/a n/a
N53 N90 S103 H322 N432 N546
Sialylated
Fucosylated
Sialylated + Fucosylated
No modification
Rat
Relative abundance (%)
0 20 40 60 80 100 120
N53 N90 N82; N90 N432 N546
Skunk
Relative abundance (%)
0 20 40 60 80 100 120
N53 N90 N216 N432 N607

### Fig. S3

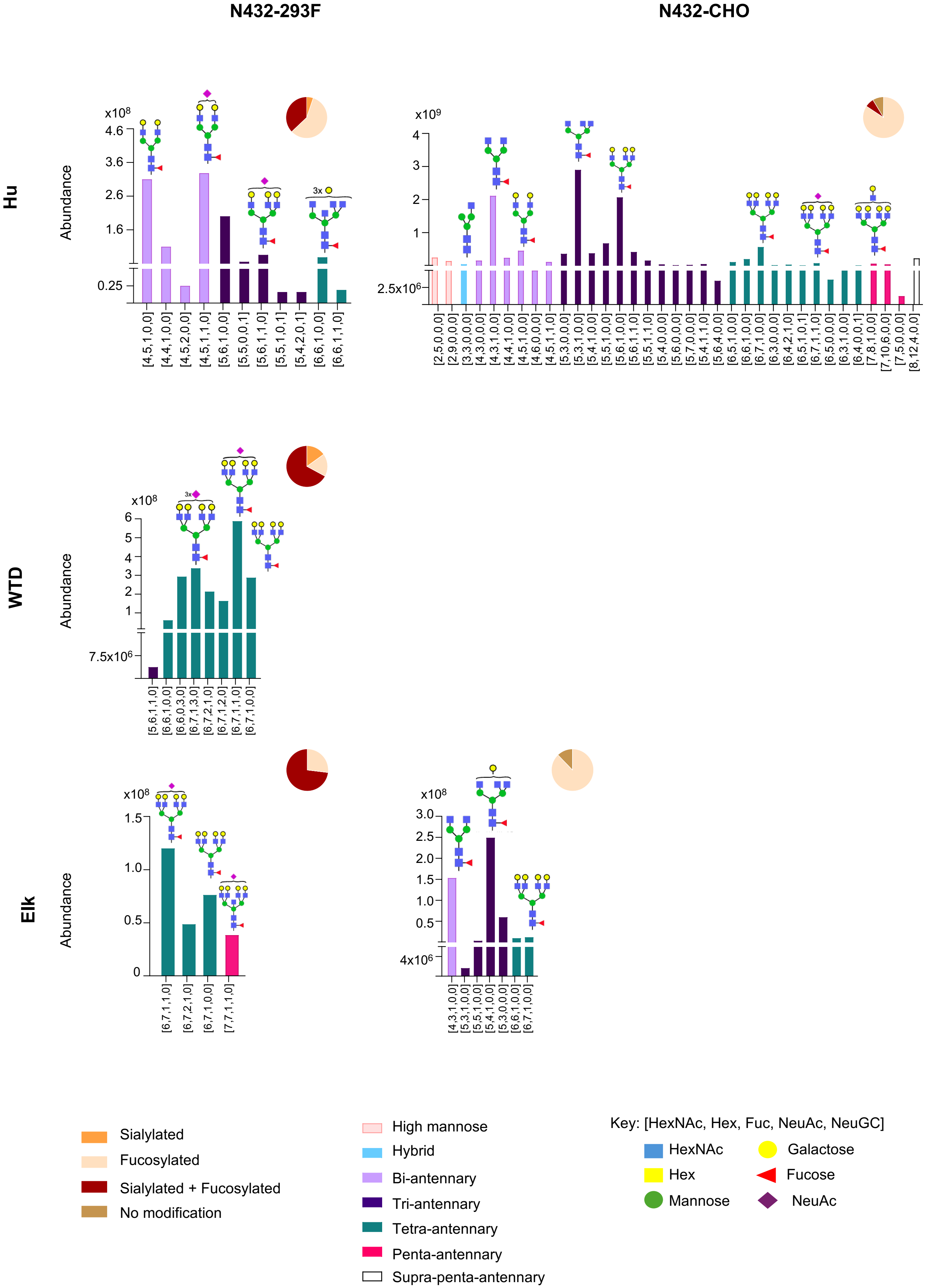

N432-293F
N432-CHO
Hu
Abundance
x$10^8$
4.6
3.6
2.6
1.6
0.25
3x
[4,5,1,0,0]
[4,4,1,0,0]
[4,5,2,0,0]
[4,5,1,1,0]
[5,6,1,0,0]
[5,5,0,0,1]
[5,6,1,1,0]
[5,5,1,0,1]
[5,4,2,0,1]
[6,6,1,0,0]
[6,6,1,1,0]
x$10^9$
4
3
2
1
2.5x$10^6$
[2,5,0,0,0]
[2,9,0,0,0]
[3,3,0,0,0]
[4,3,0,0,0]
[4,3,1,0,0]
[4,4,1,0,0]
[4,5,1,0,0]
[4,6,0,0,0]
[4,5,1,1,0]
[5,3,0,0,0]
[5,3,1,0,0]
[5,4,1,0,0]
[5,5,1,0,0]
[5,6,1,0,0]
[5,6,1,1,0]
[5,5,1,1,0]
[5,4,0,0,0]
[5,6,0,0,0]
[5,7,0,0,0]
[5,4,1,1,0]
[5,6,4,0,0]
[6,5,1,0,0]
[6,6,1,0,0]
[6,7,1,0,0]
[6,3,0,0,0]
[6,4,2,1,0]
[6,5,1,0,1]
[6,7,1,1,0]
[6,5,0,0,0]
[6,3,1,0,0]
[6,4,0,0,1]
[7,8,1,0,0]
[7,10,6,0,0]
[7,5,0,0,0]
[8,12,4,0,0]
WTD
Abundance
x$10^8$
6
5
4
3
2
1
7.5x$10^6$
3x
[5,6,1,1,0]
[6,6,1,0,0]
[6,6,0,3,0]
[6,7,1,3,0]
[6,7,2,1,0]
[6,7,1,2,0]
[6,7,1,1,0]
[6,7,1,0,0]
Elk
Abundance
x$10^8$
1.5
1.0
0.5
0
[6,7,1,1,0]
[6,7,2,1,0]
[6,7,1,0,0]
[7,7,1,1,0]
x$10^8$
3.0
2.5
2.0
1.5
1.0
0.5
4x$10^6$
[4,3,1,0,0]
[5,3,1,0,0]
[5,5,1,0,0]
[5,4,1,0,0]
[5,3,0,0,0]
[6,6,1,0,0]
[6,7,1,0,0]
Sialylated
Fucosylated
Sialylated + Fucosylated
No modification
High mannose
Hybrid
Bi-antennary
Tri-antennary
Tetra-antennary
Penta-antennary
Supra-penta-antennary
Key: [HexNAc, Hex, Fuc, NeuAc, NeuGC]
HexNAc
Hex
Mannose
Galactose
Fucose
NeuAc

### Fig. S4

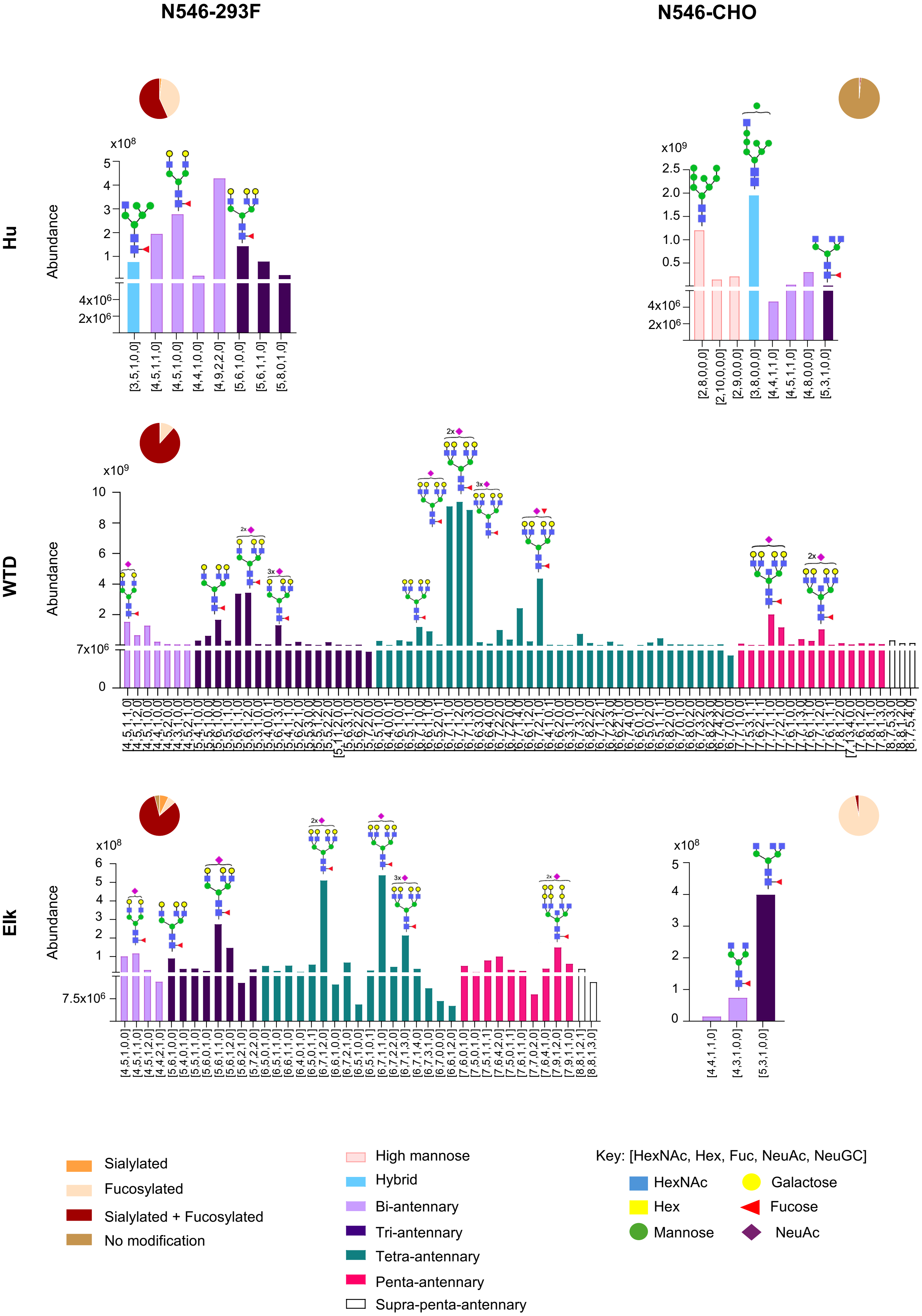

N546-293F
N546-CHO
Hu
Abundance
x$10^8$
5
4
3
2
1
4x$10^6$
2x$10^6$
[3,5,1,0,0]
[4,5,1,1,0]
[4,5,1,0,0]
[4,4,1,0,0]
[4,9,2,2,0]
[5,6,1,0,0]
[5,6,1,1,0]
[5,8,0,1,0]
x$10^9$
2.5
2.0
1.5
1.0
0.5
4x$10^6$
2x$10^6$
[2,8,0,0,0]
[2,10,0,0,0]
[2,9,0,0,0]
[3,8,0,0,0]
[4,4,1,1,0]
[4,5,1,1,0]
[4,8,0,0,0]
[5,3,1,0,0]
WTD
Abundance
x$10^9$
10
8
6
4
2
7x$10^6$
0
2x
3x
2x
3x
2x
[4,5,1,1,0]
[4,5,1,2,0]
[4,5,1,0,0]
[4,4,1,0,0]
[4,5,2,0,0]
[4,3,1,0,0]
[4,5,2,1,0]
[5,4,1,0,0]
[5,5,1,0,0]
[5,6,1,0,0]
[5,5,1,1,0]
[5,6,1,1,0]
[5,6,1,2,0]
[5,3,1,0,0]
[5,4,0,0,1]
[5,6,1,3,0]
[5,4,1,1,0]
[5,6,2,1,0]
[5,5,3,0,0]
[5,5,1,2,0]
[5,5,2,2,0]
[5,11,2,0,0]
[5,6,3,1,0]
[5,6,2,2,0]
[5,7,2,0,0]
[6,5,1,0,0]
[6,4,0,0,1]
[6,6,1,0,0]
[6,5,1,1,0]
[6,7,1,0,0]
[6,6,1,1,0]
[6,5,2,0,1]
[6,7,1,1,0]
[6,7,1,2,0]
[6,7,1,3,0]
[6,6,3,0,0]
[6,6,4,0,0]
[6,7,2,2,0]
[6,7,2,0,0]
[6,7,1,4,0]
[6,6,1,2,0]
[6,7,2,1,0]
[6,4,1,0,1]
[6,6,2,0,0]
[6,3,1,0,0]
[6,7,3,1,0]
[6,8,2,2,0]
[6,7,1,2,1]
[6,7,2,3,0]
[6,6,2,1,0]
[6,7,4,0,0]
[6,6,0,1,0]
[6,5,0,2,0]
[6,5,1,1,1]
[6,8,2,0,0]
[6,7,0,1,0]
[6,8,0,2,0]
[6,7,3,2,0]
[6,8,2,3,0]
[6,7,4,2,0]
[6,7,0,0,0]
[7,7,1,0,0]
[7,5,3,1,1]
[7,6,2,1,1]
[7,7,1,1,0]
[7,7,2,1,0]
[7,6,1,0,0]
[7,7,1,3,0]
[7,6,1,1,0]
[7,7,1,2,0]
[7,6,1,1,1]
[7,8,1,2,0]
[7,13,4,0,0]
[7,6,1,2,0]
[7,8,1,1,0]
[7,8,1,3,0]
[8,7,5,3,0]
[8,8,1,2,0]
[8,7,5,4,0]
Elk
Abundance
x$10^8$
6
5
4
3
2
1
7.5x$10^6$
2x
3x
2x
[4,5,1,0,0]
[4,5,1,1,0]
[4,5,1,2,0]
[4,4,2,1,0]
[5,6,1,0,0]
[5,4,0,1,0]
[5,5,1,1,0]
[5,6,0,1,0]
[5,6,1,1,0]
[5,6,1,2,0]
[5,6,2,1,0]
[5,7,2,2,0]
[6,5,0,1,0]
[6,5,1,1,0]
[6,6,1,1,0]
[6,4,0,1,0]
[6,5,0,1,1]
[6,7,1,2,0]
[6,6,1,0,0]
[6,7,2,1,0]
[6,5,1,0,0]
[6,5,1,0,1]
[6,7,1,1,0]
[6,7,2,2,0]
[6,7,1,3,0]
[6,7,1,4,0]
[6,7,3,1,0]
[6,7,0,0,0]
[6,6,1,2,0]
[7,6,0,1,0]
[7,5,0,1,0]
[7,5,1,1,1]
[7,6,4,2,0]
[7,5,0,1,1]
[7,6,1,1,0]
[7,7,0,2,0]
[7,6,4,1,0]
[7,9,1,2,0]
[7,9,1,1,0]
[8,8,1,2,1]
[8,8,1,3,0]
x$10^8$
5
4
3
2
1
0
[4,4,1,1,0]
[4,3,1,0,0]
[5,3,1,0,0]
Sialylated
Fucosylated
Sialylated + Fucosylated
No modification
High mannose
Hybrid
Bi-antennary
Tri-antennary
Tetra-antennary
Penta-antennary
Supra-penta-antennary
Key: [HexNAc, Hex, Fuc, NeuAc, NeuGC]
HexNAc
Hex
Mannose
Galactose
Fucose
NeuAc

### Fig. S5

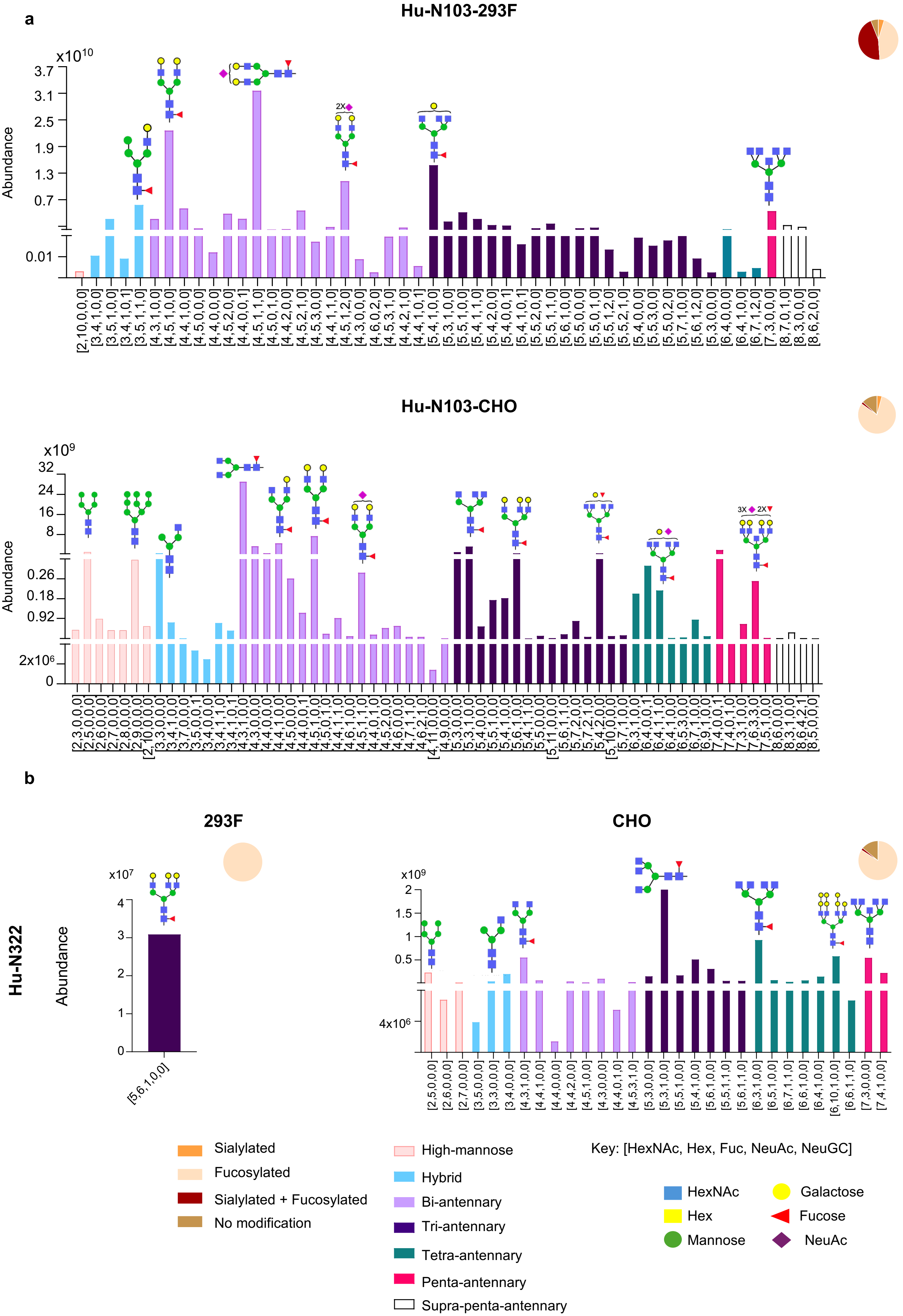

a
Hu-N103-293F
Abundance
x$10^{10}$
3.7
3.1
2.5
1.9
1.3
0.7
0.01
2X
[2,10,0,0,0] [3,4,1,0,0] [3,5,1,0,0] [3,4,1,0,1] [3,5,1,1,0] [4,3,1,0,0] [4,5,1,0,0] [4,4,1,0,0] [4,5,0,0,0] [4,4,0,0,0] [4,5,2,0,0] [4,4,0,0,1] [4,5,1,1,0] [4,5,0,1,0] [4,4,2,0,0] [4,5,2,1,0] [4,5,3,0,0] [4,4,1,1,0] [4,5,1,2,0] [4,3,0,0,0] [4,6,0,2,0] [4,5,3,1,0] [4,4,2,1,0] [4,4,1,0,1] [5,4,1,0,0] [5,3,1,0,0] [5,5,1,0,0] [5,4,1,1,0] [5,4,2,0,0] [5,4,0,0,1] [5,4,1,0,1] [5,5,2,0,0] [5,5,1,1,0] [5,6,1,0,0] [5,5,0,0,0] [5,5,0,1,0] [5,5,1,2,0] [5,5,2,1,0] [5,4,0,0,0] [5,5,3,0,0] [5,5,0,2,0] [5,7,1,0,0] [5,6,1,2,0] [5,3,0,0,0] [6,4,0,0,0] [6,4,1,0,0] [6,7,1,2,0] [7,3,0,0,0] [8,7,0,1,0] [8,3,0,0,0] [8,6,2,0,0]
Hu-N103-CHO
Abundance
x$10^{9}$
32
24
16
8
0.26
0.18
0.92
2x$10^{6}$
0
3X 2X
[2,3,0,0,0] [2,5,0,0,0] [2,6,0,0,0] [2,7,0,0,0] [2,8,0,0,0] [2,9,0,0,0] [2,10,0,0,0] [3,3,0,0,0] [3,4,1,0,0] [3,7,0,0,0] [3,5,0,0,1] [3,4,0,0,0] [3,4,1,1,0] [3,4,1,0,1] [4,3,1,0,0] [4,3,0,0,0] [4,4,0,0,0] [4,4,1,0,0] [4,5,0,0,0] [4,4,0,0,1] [4,5,1,0,0] [4,5,0,1,0] [4,4,1,1,0] [4,6,1,0,0] [4,5,1,1,0] [4,4,0,1,0] [4,5,2,0,0] [4,6,0,0,0] [4,7,1,1,0] [4,6,2,1,0] [4,11,0,0,0] [4,9,0,0,0] [5,3,0,0,0] [5,3,1,0,0] [5,4,0,0,0] [5,5,1,0,0] [5,4,1,0,0] [5,6,1,0,0] [5,4,1,1,0] [5,5,0,0,0] [5,11,0,0,0] [5,6,1,1,0] [5,7,2,0,0] [5,7,2,1,0] [5,4,2,0,0] [5,10,0,0,0] [5,7,1,0,0] [6,3,1,0,0] [6,4,0,0,1] [6,4,1,1,0] [6,4,1,0,0] [6,5,3,0,0] [6,7,1,0,0] [6,9,1,0,0] [7,4,0,0,1] [7,4,0,1,0] [7,3,1,0,0] [7,6,3,3,0] [7,5,1,0,0] [8,6,0,0,0] [8,3,1,0,0] [8,6,4,2,1] [8,5,0,0,0]
b
Hu-N322
293F
Abundance
x$10^{7}$
4
3
2
1
0
[5,6,1,0,0]
CHO
x$10^{9}$
2
1.5
1
0.5
4x$10^{6}$
[2,5,0,0,0] [2,6,0,0,0] [2,7,0,0,0] [3,5,0,0,0] [3,3,0,0,0] [3,4,0,0,0] [4,3,1,0,0] [4,4,1,0,0] [4,4,0,0,0] [4,4,2,0,0] [4,5,1,0,0] [4,3,0,0,0] [4,4,0,1,0] [4,5,3,1,0] [5,3,0,0,0] [5,3,1,0,0] [5,5,1,0,0] [5,4,1,0,0] [5,6,1,0,0] [5,5,1,1,0] [5,6,1,1,0] [6,3,1,0,0] [6,5,1,0,0] [6,7,1,1,0] [6,6,1,0,0] [6,4,1,0,0] [6,10,1,0,0] [6,6,1,1,0] [7,3,0,0,0] [7,4,1,0,0]
Sialylated
Fucosylated
Sialylated + Fucosylated
No modification
High-mannose
Hybrid
Bi-antennary
Tri-antennary
Tetra-antennary
Penta-antennary
Supra-penta-antennary
Key: [HexNAc, Hex, Fuc, NeuAc, NeuGC]
HexNAc
Hex
Mannose
Galactose
Fucose
NeuAc

### Fig. S6

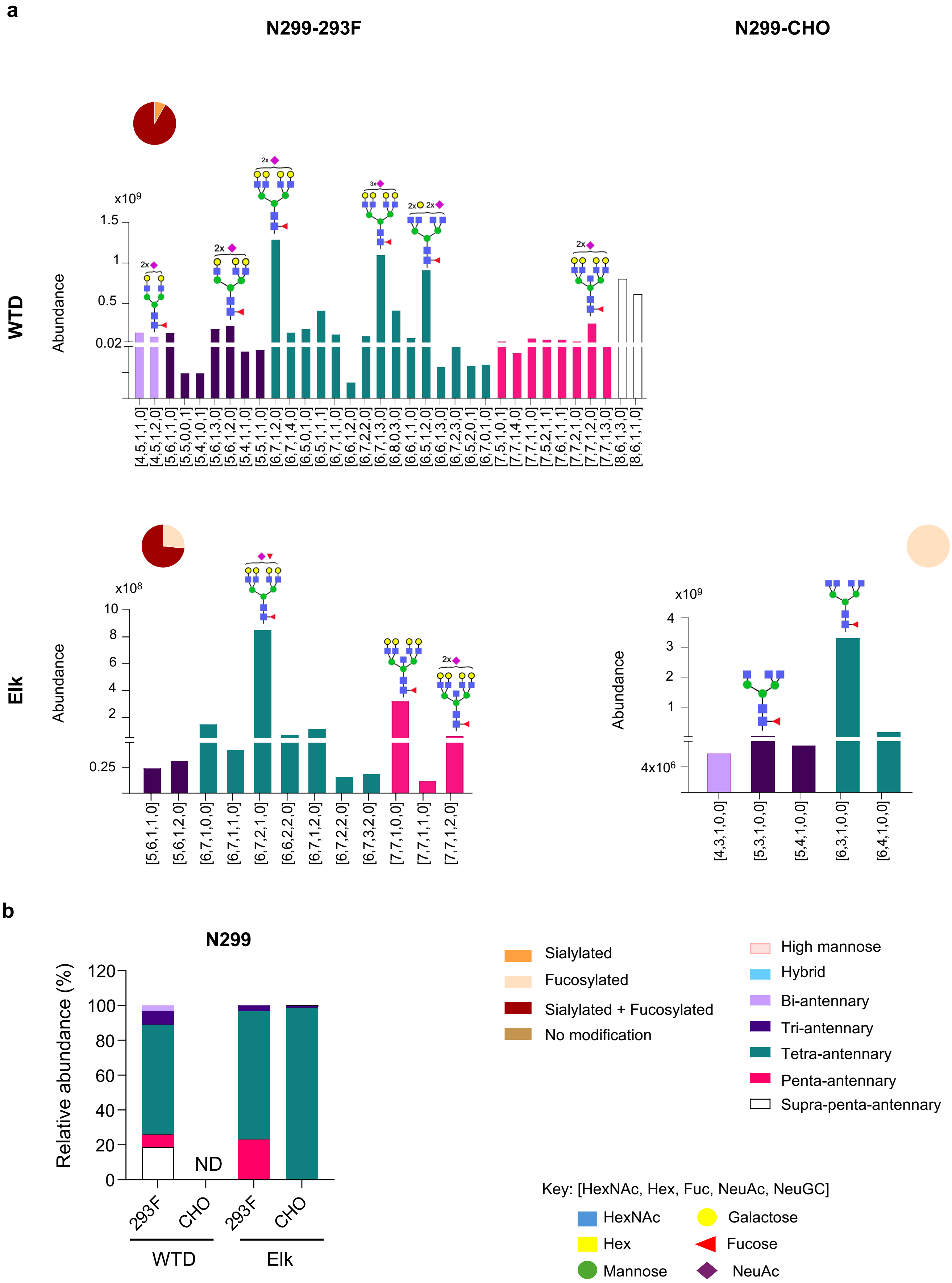


a
N299-293F
N299-CHO
WTD
Abundance
x$10^9$
1.5
1
0.5
0.02
2x
2x
2x
3x
2x 2x
2x
[4,5,1,1,0]
[4,5,1,2,0]
[5,6,1,1,0]
[5,5,0,0,1]
[5,4,1,0,1]
[5,6,1,3,0]
[5,6,1,2,0]
[5,4,1,1,0]
[5,5,1,1,0]
[6,7,1,2,0]
[6,7,1,4,0]
[6,5,0,1,0]
[6,5,1,1,1]
[6,7,1,1,0]
[6,6,1,2,0]
[6,7,2,2,0]
[6,7,1,3,0]
[6,8,0,3,0]
[6,6,1,1,0]
[6,5,1,2,0]
[6,6,1,3,0]
[6,7,2,3,0]
[6,5,2,0,1]
[6,7,0,1,0]
[7,5,1,0,1]
[7,7,1,4,0]
[7,7,1,1,0]
[7,5,2,1,1]
[7,6,1,1,1]
[7,7,2,1,0]
[7,7,1,2,0]
[7,7,1,3,0]
[8,6,1,3,0]
[8,6,1,1,0]
Elk
Abundance
x$10^8$
10
8
6
4
2
0.25
2x
[5,6,1,1,0]
[5,6,1,2,0]
[6,7,1,0,0]
[6,7,1,1,0]
[6,7,2,1,0]
[6,6,2,2,0]
[6,7,1,2,0]
[6,7,2,2,0]
[6,7,3,2,0]
[7,7,1,0,0]
[7,7,1,1,0]
[7,7,1,2,0]
Abundance
x$10^9$
4
3
2
1
4x$10^6$
[4,3,1,0,0]
[5,3,1,0,0]
[5,4,1,0,0]
[6,3,1,0,0]
[6,4,1,0,0]
b
N299
Relative abundance (%)
120
100
80
60
40
20
0
ND
293F
CHO
293F
CHO
WTD
Elk
Sialylated
Fucosylated
Sialylated + Fucosylated
No modification
High mannose
Hybrid
Bi-antennary
Tri-antennary
Tetra-antennary
Penta-antennary
Supra-penta-antennary
Key: [HexNAc, Hex, Fuc, NeuAc, NeuGC]
HexNAc
Hex
Mannose
Galactose
Fucose
NeuAc

### Fig. S7

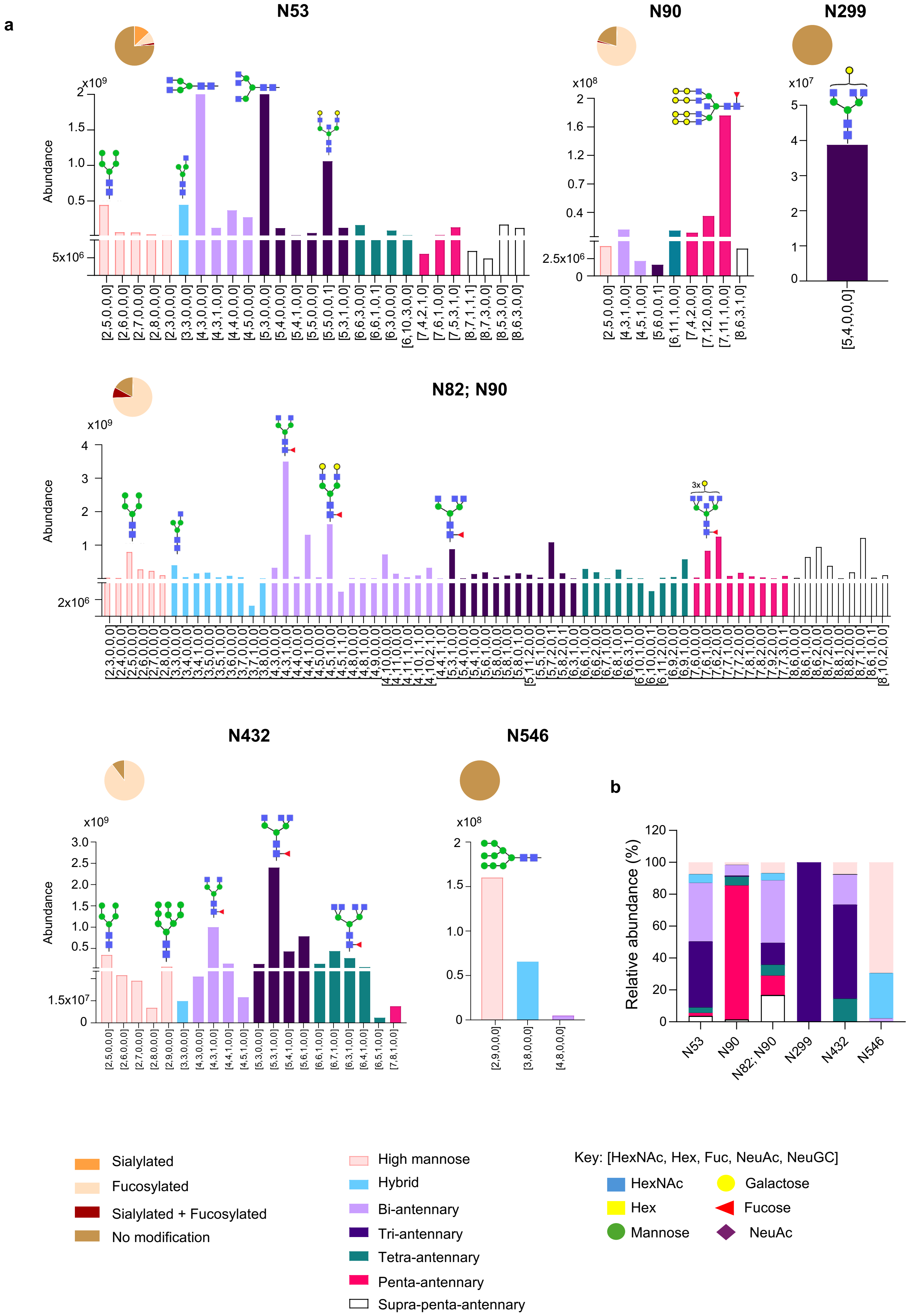


a
N53
x$10^9$
Abundance
2
1.5
1.0
0.5
5x$10^6$
[2,5,0,0,0]
[2,6,0,0,0]
[2,7,0,0,0]
[2,8,0,0,0]
[2,3,0,0,0]
[3,3,0,0,0]
[4,3,0,0,0]
[4,3,1,0,0]
[4,4,0,0,0]
[4,5,0,0,0]
[5,3,0,0,0]
[5,4,0,0,0]
[5,4,1,0,0]
[5,5,0,0,0]
[5,5,0,0,1]
[5,3,1,0,0]
[6,6,3,0,0]
[6,6,1,0,1]
[6,3,0,0,0]
[6,10,3,0,0]
[7,4,2,1,0]
[7,6,1,0,0]
[7,5,3,1,0]
[8,7,1,1,1]
[8,7,3,0,0]
[8,5,3,0,0]
[8,6,3,0,0]
N90
x$10^8$
2
1.6
1.2
0.7
0.4
2.5x$10^6$
0
[2,5,0,0,0]
[4,3,1,0,0]
[4,5,1,0,0]
[5,6,0,0,1]
[6,11,1,0,0]
[7,4,2,0,0]
[7,12,0,0,0]
[7,11,1,0,0]
[8,6,3,1,0]
N299
x$10^7$
5
4
3
2
1
0
[5,4,0,0,0]
N82; N90
x$10^9$
Abundance
4
3
2
1
2x$10^6$
3x
[2,3,0,0,0]
[2,4,0,0,0]
[2,5,0,0,0]
[2,6,0,0,0]
[2,7,0,0,0]
[2,8,0,0,0]
[3,3,0,0,0]
[3,4,0,0,0]
[3,4,1,0,0]
[3,5,0,0,0]
[3,5,1,0,0]
[3,6,0,0,0]
[3,7,0,0,0]
[3,7,1,0,0]
[3,8,0,0,0]
[4,3,0,0,0]
[4,3,1,0,0]
[4,4,0,0,0]
[4,4,1,0,0]
[4,5,0,0,0]
[4,5,1,0,0]
[4,5,1,1,0]
[4,8,0,0,0]
[4,8,1,0,0]
[4,9,0,0,0]
[4,10,0,0,0]
[4,11,0,0,0]
[4,11,1,0,0]
[4,10,1,1,0]
[4,10,2,1,0]
[4,4,1,1,0]
[5,3,1,0,0]
[5,4,0,0,0]
[5,4,1,0,0]
[5,6,1,0,0]
[5,8,0,0,0]
[5,8,1,0,0]
[5,8,0,1,0]
[5,11,2,0,0]
[5,5,1,0,0]
[5,7,2,0,1]
[5,8,2,0,1]
[6,3,1,0,0]
[6,6,1,0,0]
[6,6,2,0,0]
[6,7,1,0,0]
[6,8,1,0,0]
[6,6,3,1,0]
[6,10,1,0,0]
[6,10,0,0,1]
[6,11,2,0,0]
[6,9,2,0,0]
[6,9,1,0,0]
[7,6,0,0,0]
[7,6,1,0,0]
[7,6,2,0,0]
[7,7,1,0,0]
[7,7,2,0,0]
[7,8,1,0,0]
[7,8,2,0,0]
[7,9,2,0,0]
[7,7,3,0,1]
[8,6,0,0,0]
[8,6,1,0,0]
[8,6,2,0,0]
[8,7,2,0,0]
[8,8,1,0,0]
[8,8,2,0,0]
[8,7,1,0,0]
[8,6,1,0,1]
[8,10,2,0,0]
N432
x$10^9$
Abundance
3.0
2.5
2.0
1.5
1.0
0.5
1.5x$10^7$
0
[2,5,0,0,0]
[2,6,0,0,0]
[2,7,0,0,0]
[2,8,0,0,0]
[2,9,0,0,0]
[3,3,0,0,0]
[4,3,0,0,0]
[4,3,1,0,0]
[4,4,1,0,0]
[4,5,1,0,0]
[5,3,0,0,0]
[5,3,1,0,0]
[5,4,1,0,0]
[5,6,1,0,0]
[6,6,1,0,0]
[6,7,1,0,0]
[6,3,1,0,0]
[6,4,1,0,0]
[6,5,1,0,0]
[7,8,1,0,0]
N546
x$10^8$
2
1.5
1.0
0.5
0
[2,9,0,0,0]
[3,8,0,0,0]
[4,8,0,0,0]
b
Relative abundance (%)
120
100
80
60
40
20
0
N53
N90
N82; N90
N299
N432
N546
Sialylated
Fucosylated
Sialylated + Fucosylated
No modification
High mannose
Hybrid
Bi-antennary
Tri-antennary
Tetra-antennary
Penta-antennary
Supra-penta-antennary
Key: [HexNAc, Hex, Fuc, NeuAc, NeuGC]
HexNAc
Hex
Mannose
Galactose
Fucose
NeuAc

### Fig. S8

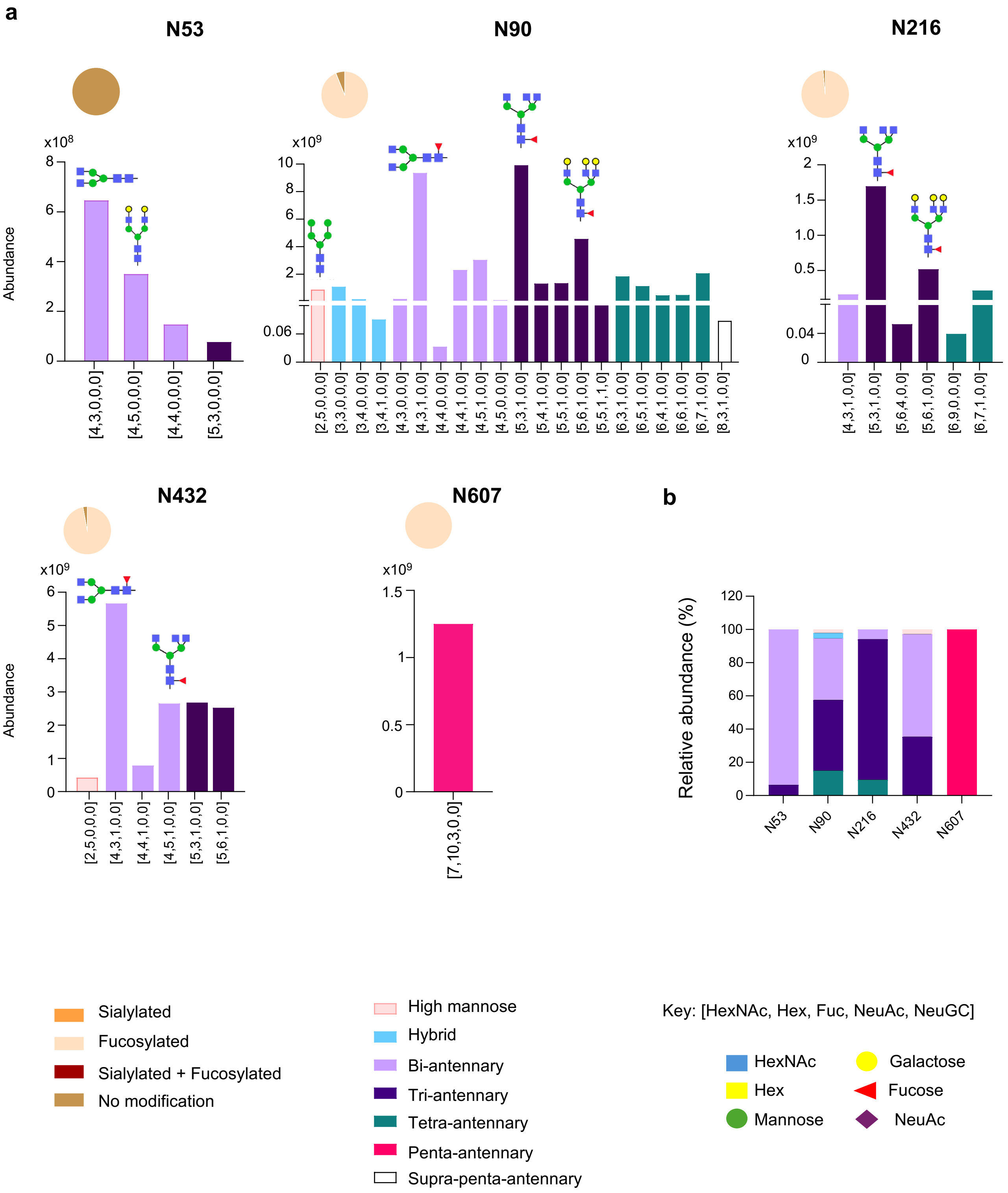

a
N53
x$10^8$
Abundance
8
6
4
2
0
[4,3,0,0,0]
[4,5,0,0,0]
[4,4,0,0,0]
[5,3,0,0,0]
N90
x$10^9$
10
8
6
4
2
0.06
0
[2,5,0,0,0]
[3,3,0,0,0]
[3,4,0,0,0]
[3,4,1,0,0]
[4,3,0,0,0]
[4,3,1,0,0]
[4,4,0,0,0]
[4,4,1,0,0]
[4,5,1,0,0]
[4,5,0,0,0]
[5,3,1,0,0]
[5,4,1,0,0]
[5,5,1,0,0]
[5,6,1,0,0]
[5,5,1,1,0]
[6,3,1,0,0]
[6,5,1,0,0]
[6,4,1,0,0]
[6,6,1,0,0]
[6,7,1,0,0]
[8,3,1,0,0]
N216
x$10^9$
2
1.5
1.0
0.5
0.04
0
[4,3,1,0,0]
[5,3,1,0,0]
[5,6,4,0,0]
[5,6,1,0,0]
[6,9,0,0,0]
[6,7,1,0,0]
N432
x$10^9$
Abundance
6
5
4
3
2
1
0
[2,5,0,0,0]
[4,3,1,0,0]
[4,4,1,0,0]
[4,5,1,0,0]
[5,3,1,0,0]
[5,6,1,0,0]
N607
x$10^9$
1.5
1
0.5
0
[7,10,3,0,0]
b
Relative abundance (%)
120
100
80
60
40
20
0
N53
N90
N216
N432
N607
Sialylated
Fucosylated
Sialylated + Fucosylated
No modification
High mannose
Hybrid
Bi-antennary
Tri-antennary
Tetra-antennary
Penta-antennary
Supra-penta-antennary
Key: [HexNAc, Hex, Fuc, NeuAc, NeuGC]
HexNAc
Hex
Mannose
Galactose
Fucose
NeuAc

### Fig. S9

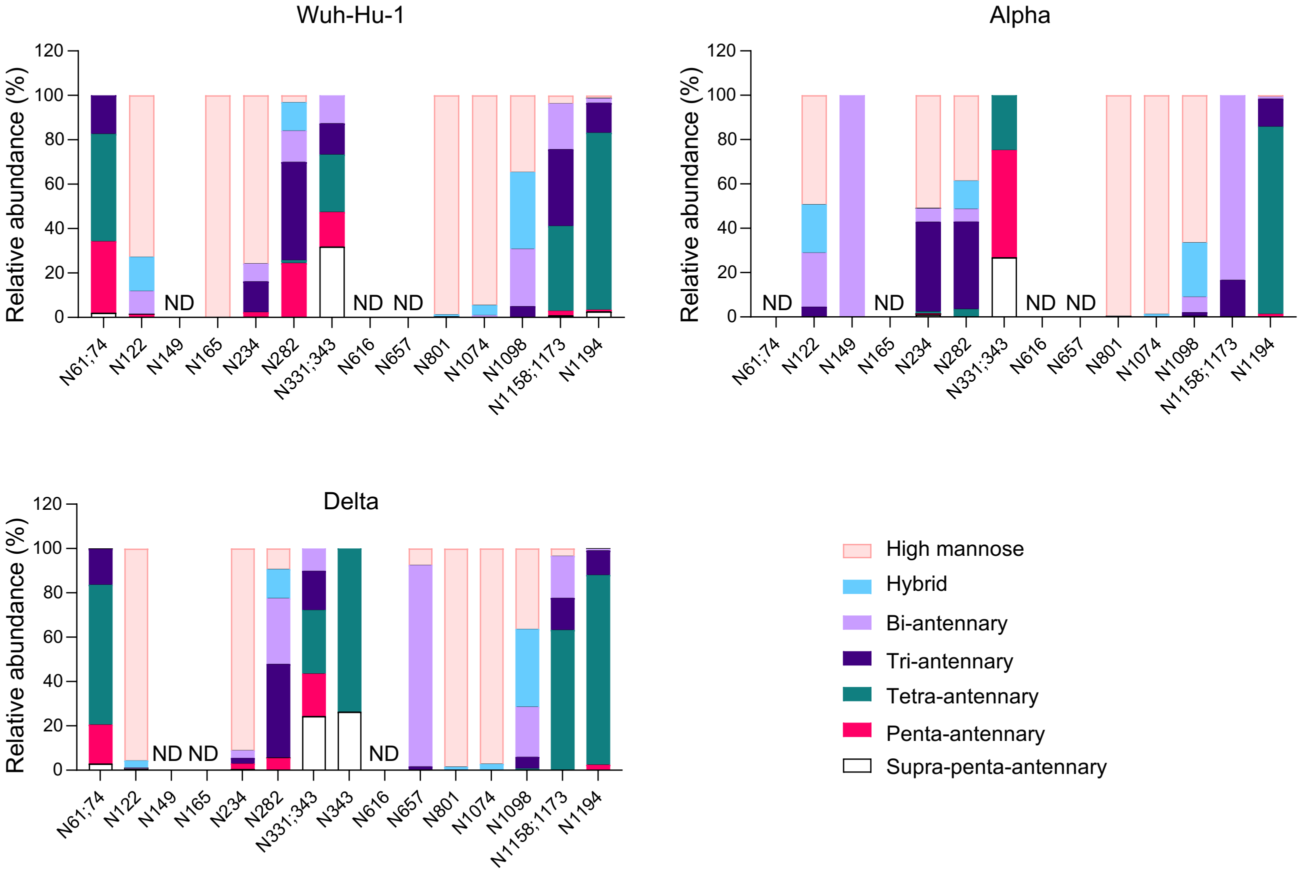

Wuh-Hu-1
Relative abundance (%)
120
100
80
60
40
20
0
ND
ND
ND
N61;74
N122
N149
N165
N234
N282
N331;343
N616
N657
N801
N1074
N1098
N1158;1173
N1194
Alpha
Relative abundance (%)
120
100
80
60
40
20
0
ND
ND
ND
ND
N61;74
N122
N149
N165
N234
N282
N331;343
N616
N657
N801
N1074
N1098
N1158;1173
N1194
Delta
Relative abundance (%)
120
100
80
60
40
20
0
ND
ND
ND
N61;74
N122
N149
N165
N234
N282
N331;343
N343
N616
N657
N801
N1074
N1098
N1158;1173
N1194
High mannose
Hybrid
Bi-antennary
Tri-antennary
Tetra-antennary
Penta-antennary
Supra-penta-antennary

### Fig. S10

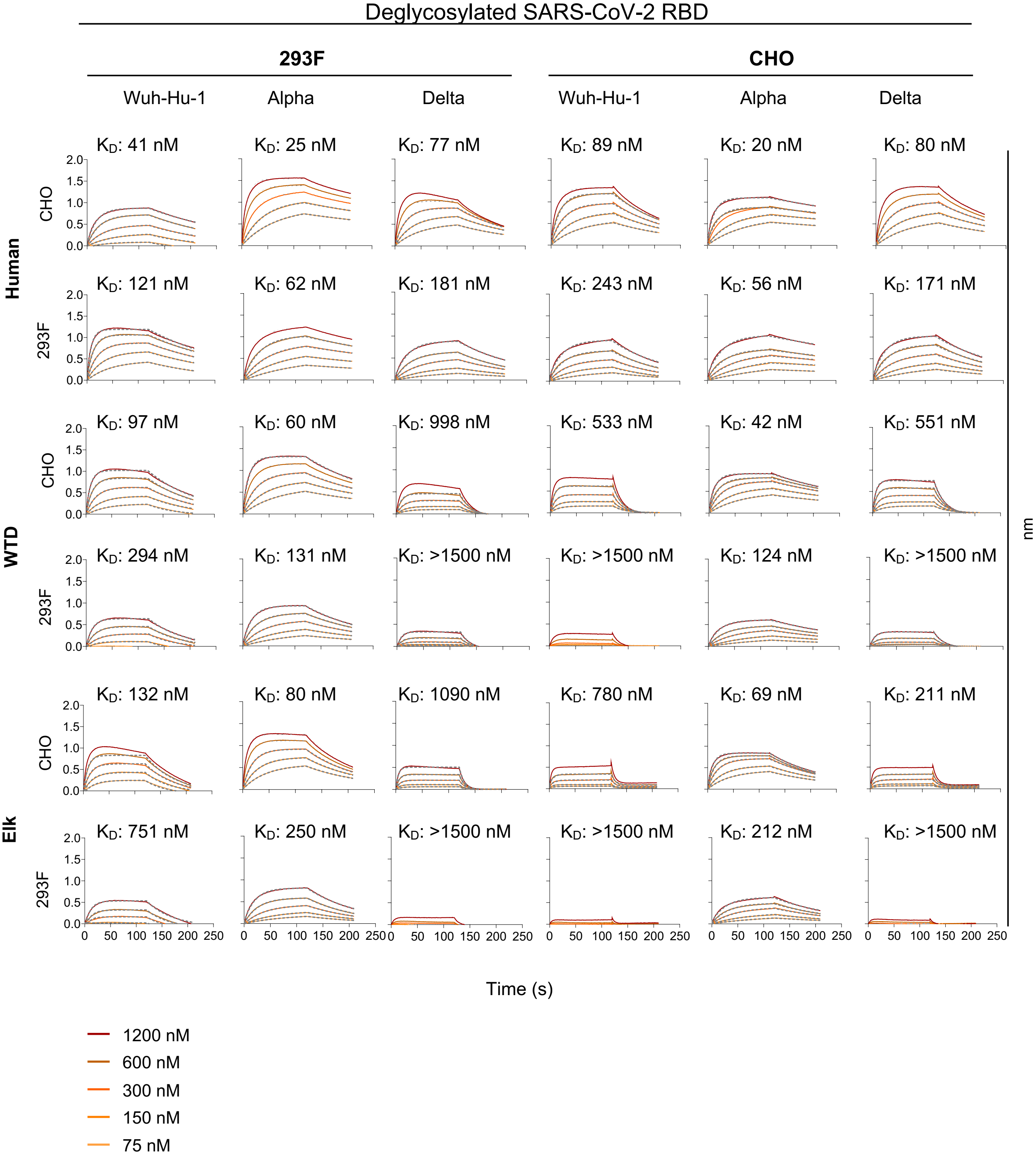


Deglycosylated SARS-CoV-2 RBD
293F
CHO
Wuh-Hu-1
Alpha
Delta
Wuh-Hu-1
Alpha
Delta
Human
CHO
$K_D$: 41 nM
$K_D$: 25 nM
$K_D$: 77 nM
$K_D$: 89 nM
$K_D$: 20 nM
$K_D$: 80 nM
2.0
1.5
1.0
0.5
0.0
293F
$K_D$: 121 nM
$K_D$: 62 nM
$K_D$: 181 nM
$K_D$: 243 nM
$K_D$: 56 nM
$K_D$: 171 nM
2.0
1.5
1.0
0.5
0.0
WTD
CHO
$K_D$: 97 nM
$K_D$: 60 nM
$K_D$: 998 nM
$K_D$: 533 nM
$K_D$: 42 nM
$K_D$: 551 nM
2.0
1.5
1.0
0.5
0.0
293F
$K_D$: 294 nM
$K_D$: 131 nM
$K_D$: >1500 nM
$K_D$: >1500 nM
$K_D$: 124 nM
$K_D$: >1500 nM
2.0
1.5
1.0
0.5
0.0
Elk
CHO
$K_D$: 132 nM
$K_D$: 80 nM
$K_D$: 1090 nM
$K_D$: 780 nM
$K_D$: 69 nM
$K_D$: 211 nM
2.0
1.5
1.0
0.5
0.0
293F
$K_D$: 751 nM
$K_D$: 250 nM
$K_D$: >1500 nM
$K_D$: >1500 nM
$K_D$: 212 nM
$K_D$: >1500 nM
2.0
1.5
1.0
0.5
0.0
0 50 100 150 200 250
0 50 100 150 200 250
0 50 100 150 200 250
0 50 100 150 200 250
0 50 100 150 200 250
0 50 100 150 200 250
nm
Time (s)
1200 nM
600 nM
300 nM
150 nM
75 nM
